# FADD and caspase-8 promote optimal activation of the Pyrin inflammasome

**DOI:** 10.64898/2026.11.28.769821

**Authors:** Danyang Li, Coleman Komishane, Katherine Doherty, Julianna R. Blanco, Pedro H. V. Saavedra

## Abstract

Inflammasomes are multi-protein complexes that drive caspase-1-dependent maturation of IL-1β and IL-18, and an inflammatory type of cell death termed pyroptosis. While caspase-8 has been implicated in inflammasome regulation, its role during activation of the Pyrin (encoded by *Mefv*) inflammasome remains unclear. Here, we show that activation of the Pyrin inflammasome elicits caspase-1-independent maturation of IL-1β, but not IL-18, in a manner strictly dependent on Pyrin and the adaptor protein ASC. Moreover, IL-1β maturation was abolished in combined absence of caspase-1 and caspase-8. Loss of caspase-8 or defective caspase-8 autoprocessing in macrophages led to reduced caspase-1 activation, GSDMD cleavage and IL-18 maturation despite unaltered gene expression of *Casp1* and *Mefv*. Unexpectedly, caspase-8 recruitment and processing within ASC specks, but not its catalytic activity, occurred independently of FADD. Finally, we demonstrate that caspase-8 serves as a backup mechanism to ensure Pyrin-induced cell death in the absence of caspase-1. Thus, caspase-8 not only provides an alternative proteolytic route to mature IL-1β but also optimizes caspase-1 activation independently of its role in transcriptional regulation. These data refine current models of inflammasome signaling by placing FADD and caspase-8 as multifunctional effectors and facilitators of Pyrin inflammasome activation during pathogen-mediated perturbations of host cytoskeleton integrity.

## Introduction

Inflammasomes are innate immune sensors that surveil the cytosol for sterile and microbial threats^1^. Upon activation, they assemble into large multi-protein platforms that mediate activation of the cysteine protease caspase-1^2^. Caspase-1 drives maturation of the pro-inflammatory cytokines interleukin (IL)-1β and IL-18, and cleaves the pore-forming protein gasdermin D (GSDMD)^1^. The released N-terminal fragment of GSDMD forms pores in the plasma membrane that permit extracellular release of mature IL-1β and IL-18, and cause a lytic form of cell death termed pyroptosis^3–8^. Inflammasome activation contributes to host defense against diverse pathogens and is also involved in the immunopathology of metabolic, neurodegenerative and autoinflammatory diseases^9^.

Notably, previous studies revealed that activation of the classic inflammasomes AIM2, NLRP1b, NLRP3 and NLRC4 leads to recruitment and activation of caspase-8 in an ASC-dependent manner^10–16^, which promotes apoptosis and maturation of IL-1β when caspase-1 is absent in the context of AIM2, NLRP3 and NLRC4. AIM2 and NLRP3 are Pyrin domain (PYD)-based sensors that require the adaptor protein ASC for caspase-1 activation^17^. The CARD-based sensors NLRP1b and NLRC4 engage caspase-1 directly through CARD-CARD interactions independently of ASC^18,19^, and caspase-8 is dispensable for caspase-1 activation following activation of NLRP1b and NLRC4^20^. Interestingly, the adaptor protein FADD and caspase-8, which are commonly associated with death receptor signaling, regulate activation of the NLRP3 inflammasome through transcriptional and post-translational mechanisms^13^. The Pyrin inflammasome, encoded by *Mefv*, is a PYD-based innate immune sensor that detects inactivation of Rho GTPases, most notably by microbial toxins such as *Clostridioides difficile* toxins TcdA and TcdB^21^. While most inflammasomes are well studied, regulatory mechanisms of Pyrin activation remain poorly defined, and whether FADD and caspase-8 contribute to activation of the Pyrin inflammasome is unknown.

Here, we show that caspase-8 contributes to optimal activation of the Pyrin inflammasome. Caspase-8 is activated following Pyrin engagement and is recruited to the ASC speck, where it facilitates caspase-1 activation and the processing of its substrates IL-1β, IL-18 and GSDMD, independently of its role in NF-κB-dependent gene expression. Moreover, this function requires caspase-8 autoprocessing. Beyond supporting caspase-1 activation, caspase-8 sustains IL-1β maturation when caspase-1 is absent, whereas IL-18 maturation and GSDMD cleavage remain strictly caspase-1-dependent. Surprisingly, FADD was dispensable for caspase-8 recruitment to ASC and for its processing within the speck but contributed to caspase-1 activation. In the absence of caspase-1, caspase-8 served as a backup executioner of Pyrin-driven cell death. Finally, experiments in primary human macrophages recapitulated these findings, establishing caspase-8 as a conserved component of the Pyrin inflammasome across species.

## Results

### Pyrin activation drives IL-1β maturation in the absence of caspase-1

Pyrin, encoded by the *Mefv* gene, is known to assemble an inflammasome complex that mediates activation of caspase-1, maturation and subsequent release of IL-1β and IL-18 following inactivation of the GTPase RhoA^21–23^. Previous studies showed that *C. difficile* toxins TcdA and TcdB are potent activators of the Pyrin inflammasome in macrophages^24,25^. Interestingly, we previously observed that infection with *C. difficile* induces notable IL-1β maturation in the absence of caspase-1^24^. We confirmed these results and observed that IL-1β maturation was completely abolished in *Mefv^−/−^* and *Asc^−/−^* but not *Casp1/11^−/−^* or *Casp1^−/−^* bone marrow-derived macrophages (BMDMs) infected with *C. difficile* (Fig. S1a,b and Fig. 1a). In contrast, maturation of IL-18 was completely dependent on caspase-1 (Fig. S1c), whereas secretion of the inflammasome-independent cytokine IL-6 remained unaffected across all genotypes tested (Fig. S1d). Toxigenic but not a non-toxigenic mutant of *C. difficile* induces activation of the Pyrin inflammasome^24^. Therefore, we sought to define the relative contribution between TcdA and TcdB in caspase-1-independent IL-1β maturation. Intoxication of LPS-primed BMDMs with recombinant TcdA or TcdB led to caspase-1 cleavage and maturation of IL-1β in WT, but not *Mefv^−/−^* and *Asc^−/−^* BMDMs, as expected (Fig. 1b,c). Notably, IL-1β maturation could be detected in *Casp1^−/−^* BMDMs intoxicated with TcdB, but not TcdA, suggesting a dominant role for TcdB in promoting caspase-1-independent IL-1β processing. Collectively, these results suggest that additional proteases other than caspase-1 may, to a limited extent, contribute to Pyrin– and ASC-dependent IL-1β secretion in *C. difficile*-infected macrophages.

**Figure 1.**
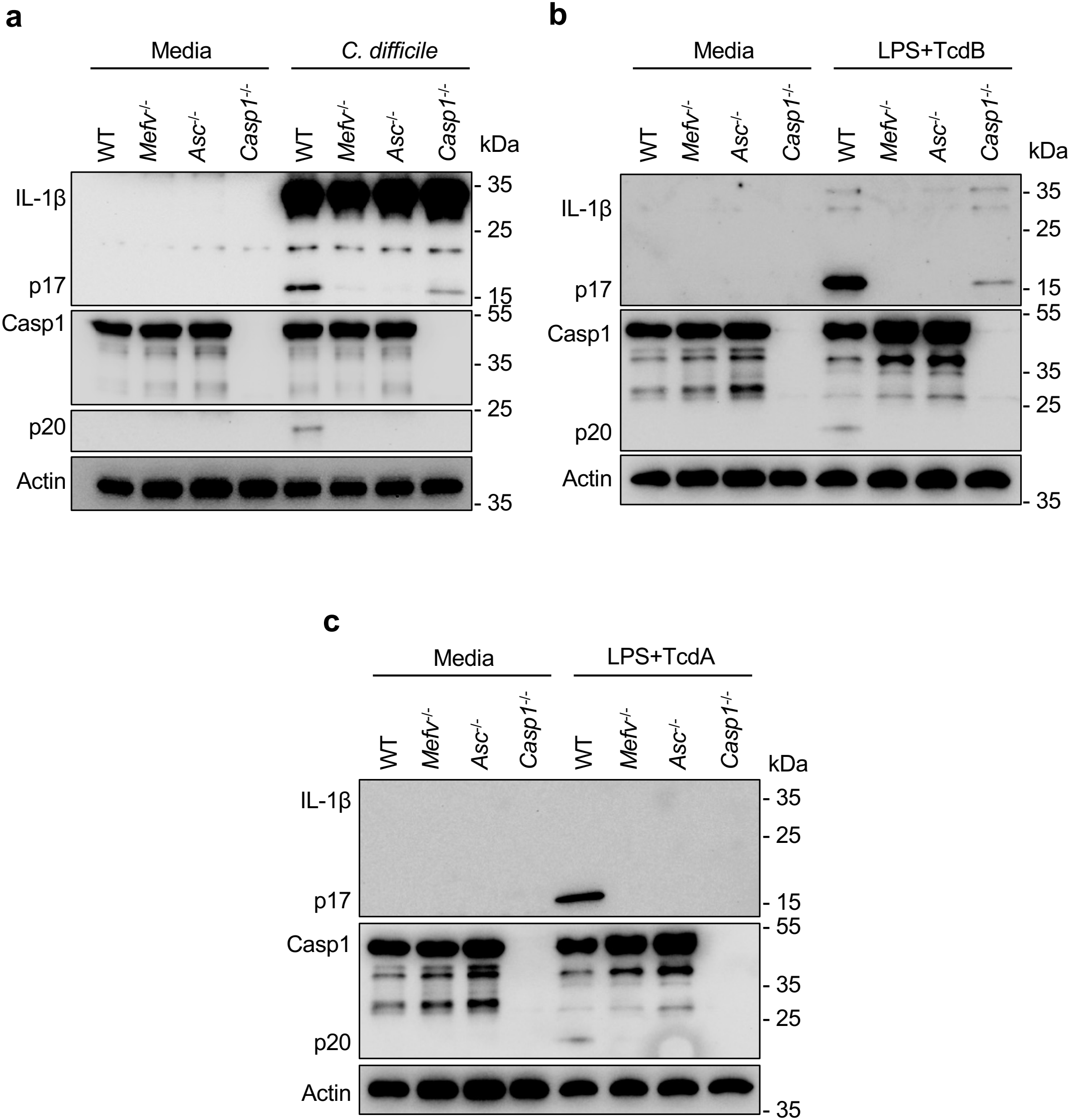
Pyrin activation drives IL-1β maturation in the absence of caspase-1. BMDMs from WT, *Mefv^−/−^*, *Asc^−/−^* and *Casp1^−/−^* mice were **(a)** infected with *C. difficile* (MOI 10; 21 hours), primed with LPS (2 hours) prior stimulation with **(b)** recombinant TcdA and **(c)** recombinant TcdB for 16 hours. Cell lysates and supernatant were collected for detection of IL-1β, caspase-1 and actin by Western blot. Data are representative of at least three independent experiments.

### Caspase-8 contributes to caspase-1 cleavage and cytokine maturation during Pyrin activation

Several studies have reported that caspase-8 can promote processing of IL-1β under certain experimental conditions^26–29^, including during activation of the AIM2 and NLRC4 inflammasomes, most notably in the absence of caspase-1^10,11,30^. Whether engagement of the Pyrin inflammasome leads to caspase-8 activation is unknown. We observed low levels of caspase-8 activation in WT BMDMs infected with *C. difficile*, whereas robust caspase-8 cleavage was observed in the same conditions in *Casp1^−/−^* BMDMs (Fig. 2a), similar to observations following activation of the Nlrp1b and NLRC4 inflammasomes^12^. To directly establish the contribution of caspase-8 to Pyrin-induced IL-1β maturation, we utilized BMDMs from *Ripk3^−/−^Casp8^−/−^* mice, which are protected from RIPK3-dependent necroptosis and embryonic lethality that occurs in the absence of caspase-8^31–33^. Upon *C. difficile* infection, WT and *Ripk3^−/−^* BMDMs exhibited comparable caspase-1 activation and IL-1β maturation (Fig. 2a), demonstrating that RIPK3 deficiency alone does not affect activation of the Pyrin inflammasome. In contrast, IL-1β maturation was significantly reduced in *Ripk3^−/−^Casp8*^−/−^ BMDMs to levels similar to those observed in *Casp1*^−/−^ cells (Fig. 2a). Notably, caspase-1 cleavage was also reduced in *Ripk3^−/−^Casp8*^−/−^ BMDMs (Fig. 2a). GSDMD cleavage into the p30 fragment was exclusively dependent on caspase-1 because *Casp1*^−/−^ cells displayed no cleaved GSDMD, whereas *Ripk3^−/−^Casp8*^−/−^ BMDMs showed reduced cleavage, likely reflecting the abrogated caspase-1 activation in these cells (Fig. 2a). In agreement with impaired caspase-1 activation, we also observed reduced maturation and secretion of IL-18 in supernatants from *Ripk3^−/−^Casp8*^−/−^ BMDMs (Fig. 2b). Remarkably, combined deficiency of caspase-1 and caspase-8 using *Ripk3^−/−^Casp1^−/−^Casp8*^−/−^ BMDMs completely abolished maturation of both IL-1β and IL-18 (Fig. 2a,b). Moreover, we observed similar results in cells intoxicated with TcdB (Fig. 2c,d). Importantly, individual or combined chemical inhibition of caspase-1 and caspase-8 in WT BMDMs with VX-765 and Z-IETD-fmk, respectively, mirrored our findings in gene-targeted BMDMs infected with *C. difficile* (Fig. S3a,b). Thus, these data suggest an important role for caspase-8 in contributing to optimal Pyrin inflammasome activation.

**Figure 2.**
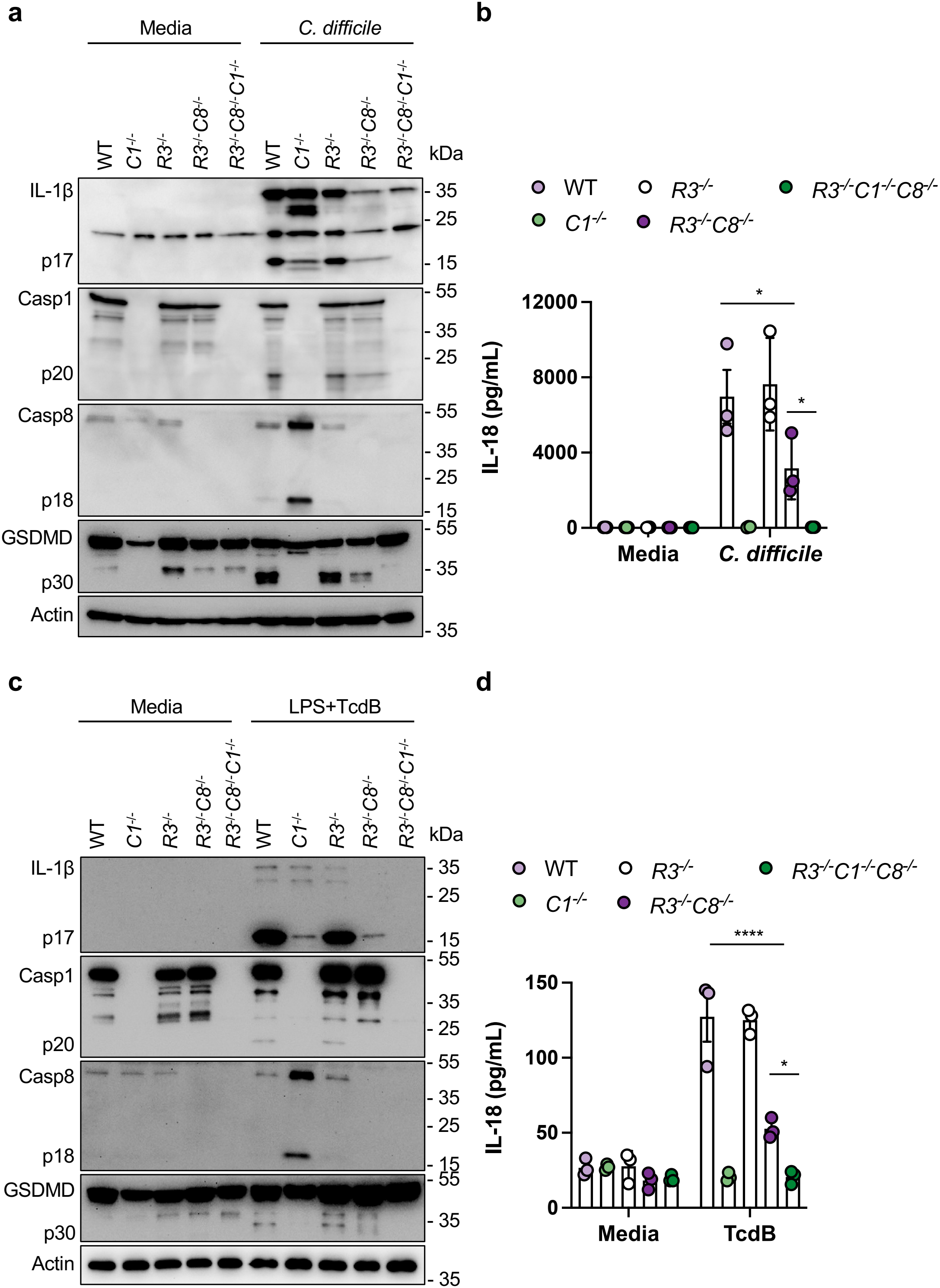
Caspase-8 contributes to caspase-1 cleavage and cytokine maturation during Pyrin activation. BMDMs from WT, *Casp1^−/−^* (*C1^−/−^*), *Ripk3^−/−^* (*R3^−/−^*), *Ripk3^−/−^Casp8^−/−^*(*R3^−/−^C8^−/−^*) and *Ripk3^−/−^Casp8^−/−^Casp1^−/−^*(*R3^−/−^C8^−/−^C1^−/−^*) mice were **(a,b)** infected with *C. difficile* (MOI 10; 21 hours), or **(c,d)** primed with LPS (2 hours) prior stimulation with recombinant TcdB for 16 hours. **(a,c)** Cell lysates and supernatant were collected for detection of IL-1β, caspase-1, caspase-8, GSDMD and actin by Western blot. **(b,d)** IL-18 levels were analyzed from cell-free supernatants by Luminex. Data are representative of at least three independent experiments. *p<0.05, ****p<0.0001 by 2way-ANOVA.

Caspase-8 modulates NF-κB-driven inflammatory gene expression downstream of Toll-like receptor (TLR) and tumor-necrosis factor receptor (TNFR) stimulation by cleaving and inactivating N4BP1^34^, a negative regulator of inflammatory cytokine production. In agreement, loss of caspase-8 led to reduced levels of pro-IL-1β and IL-6 following *C. difficile* infection (Fig. 2a and S2a) and TcdB intoxication upon LPS-priming (Fig. 2c and S2b), whereas TNF-α production was not affected to the same extent (Fig. S2c,d). Analysis of multiple RNA-sequencing (RNA-seq) public databases revealed that while LPS-mediated activation of TLR4 failed to upregulate expression of several inflammatory mediators in *Ripk3^−/−^Casp8*^−/−35^ and *Mlkl^−/−^ Casp8^−/−^*^34^ BMDMs such as *Il1a*, *Il1b*, *Il6*, *Il12b*, *Cxcl1*, *Cxcl2* and *Nlrp3*; expression of *Mefv* was unaffected by caspase-8 deficiency (Fig. S2e,f), arguing against the possibility that reduced caspase-1 activation and cytokine processing is a result of defective Pyrin expression, as is the case in the context of the NLRP3 inflammasome, which depends on NF-κB-dependent transcriptional upregulation^13,36^. This is further corroborated with the observation that cleaved GSDMD and mature IL-18, which is a cytokine that is constitutively expressed, are also diminished in the absence of caspase-8 protein or its catalytic activity (Fig. 2a-d and Fig. S3b). Collectively, these data reinforce that caspase-8 contributes to activation of the Pyrin inflammasome independently of its role in NF-κB-mediated gene expression.

### Caspase-8 autoprocessing contributes to optimal caspase-1 activation

Caspase-8 is recruited to oligomeric platforms where homodimerization drives its autoprocessing at Asp387 (D387), yielding a fully active heterotetramer with two functional active sites each formed by a large and small catalytic subunit^37,38^. This homodimer-dependent autoprocessing is required for caspase-8 to cleave its canonical apoptotic substrates Bid, caspase-3, and caspase-7^38^. Caspase-8 also forms heterodimers with the catalytically inactive paralog cFLIP, which retain proteolytic activity through an active site less dependent on autoprocessing^39,40^. As a result, the caspase-8/cFLIP heterodimer possess sufficient catalytic activity to cleave RIPK1, thus suppressing necroptosis^41,42^. Because loss of caspase-8 or of its catalytic activity diminished Pyrin inflammasome responses, we asked which of these two forms of caspase-8 is responsible. Caspase-8 might act as a fully autoprocessed homodimer, or the restricted activity of the caspase-8/cFLIP heterodimer might be sufficient to support caspase-1 activation. To distinguish between these possibilities, we leveraged BMDMs from *Casp8^D387A/D387A^* (referred here as *Casp8^DA/DA^*) knock-in mice, in which the caspase-8 autoprocessing site is ablated by substitution of alanine for aspartate at position 387 (D387A)^43^. Importantly, whereas caspase-8 deficiency is embryonically lethal, *Casp8^DA/DA^* mice are viable because the caspase-8/cFLIP heterodimer is able to suppress necroptosis, as previously mentioned. Infection with *C. difficile* or intoxication with TcdB induced caspase-8 cleavage in WT but not *Casp8^DA/DA^* BMDMs (Fig. 3a,c). Despite small differences observed in caspase-1 cleavage, IL-1β maturation was consistently impaired in *Casp8^DA/DA^* BMDMs (Fig. 3a-d). We also observed reduced secretion of IL-18 and cleavage of GSDMD into the p30 fragment in these cells, indicating that caspase-8 autoprocessing facilitates optimal caspase-1 activation (Fig. 3a-d). Because we observed defective NF-κB-dependent cytokine secretion during *C. difficile* infection in the absence of caspase-8 (Fig. 2a and Fig. S2a), we sought to verify whether caspase-8 autoprocessing plays a role in this context. To address this question, we performed bulk RNA-seq on WT and *Casp8^DA/DA^* BMDMs following *C. difficile* infection. RNA-seq analysis revealed minimal transcriptional differences between WT and *Casp8^DA/DA^* cells (Fig. 3e), with canonical NF-κB-responsive genes such as *Il1a*, *Il1b*, *Cxcl1*, *Cxcl2* and *Nlrp3* being unaffected, and *Il6* and *Il12b* being slightly downregulated. Consistent with this, IL-6 secretion was minimally reduced whereas TNF-α was unaltered in *Casp8^DA/DA^* BMDMs (Fig. S4a,b). Moreover, similar to *C. difficile* infection, RNA-seq analysis of LPS-stimulated cells showed negligible differences in overall differentially expressed genes and none in the canonical NF-κB-dependent genes (Fig. 3f), which was reflected at the protein level (Fig. S4c,d), and is consistent with a previous study demonstrating that caspase-8 autoprocessing is dispensable for TLR-induced cytokine production^35^. In agreement with these findings, we observed comparable cleavage of N4BP1 following *C. difficile* infection or LPS priming in *Casp8^DA/DA^* BMDMs (Fig. 3a,c), indicating that the catalytic activity of the caspase-8/cFLIP heterodimer is sufficient to mediate N4BP1 cleavage during TLR signaling. Notably, *Mefv* and *Nlrp3* expression were unchanged either during *C. difficile* infection or LPS-priming in *Casp8^DA/DA^* BMDMs (Fig. 3e,f). Collectively, these data indicate that caspase-8 autoprocessing promotes optimal activation of caspase-1 and processing of its downstream substrates during engagement of the Pyrin inflammasome, and that the residual activity retained by the caspase-8/cFLIP heterodimer in *Casp8^DA/DA^* cells is not as efficient as the caspase-8 homodimer.

**Figure 3.**
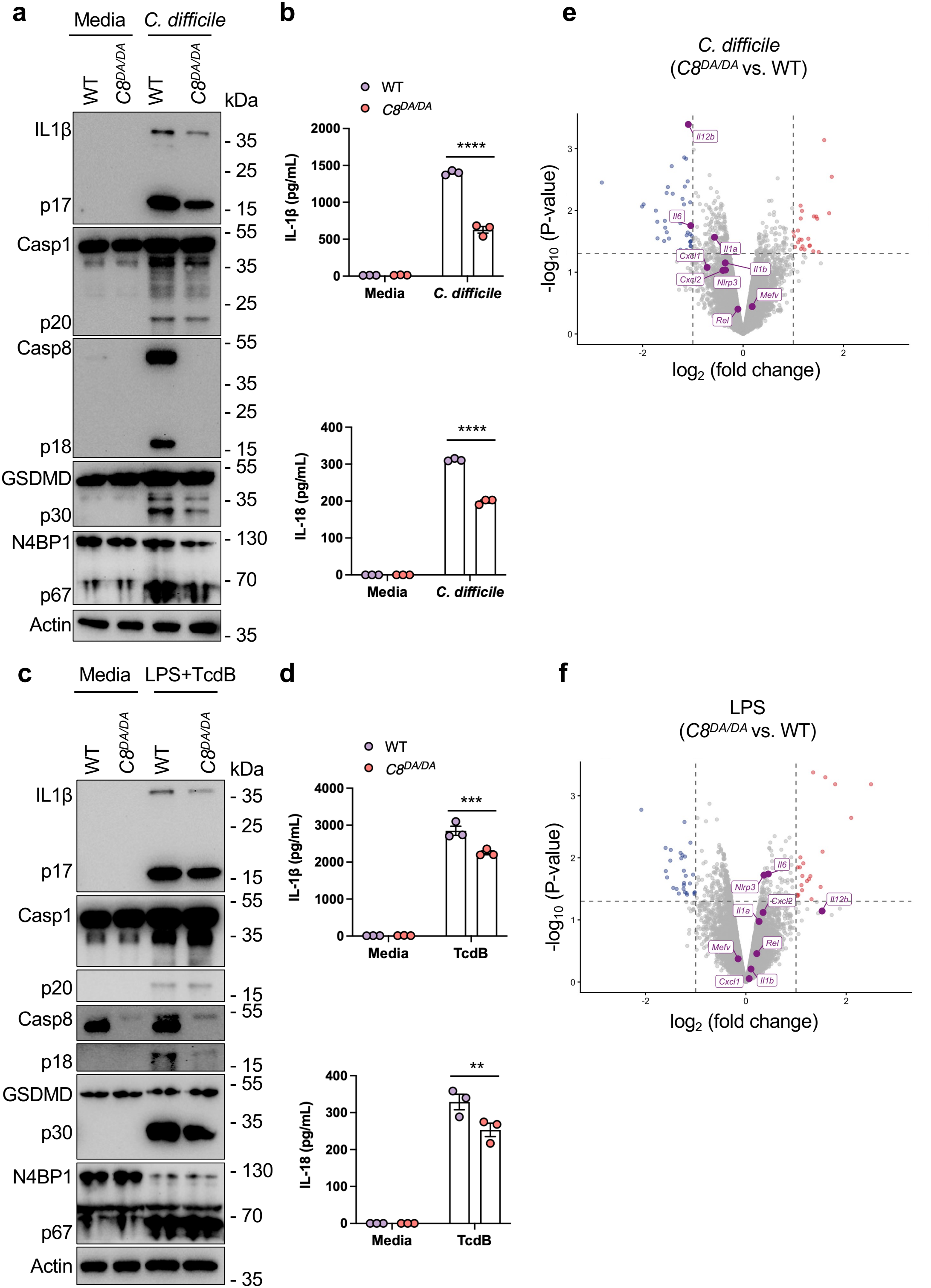
Caspase-8 autoprocessing contributes to optimal caspase-1 activation. BMDMs from WT, and *Casp8^DA/DA^* (*C8^DA/DA^*) mice were **(a,b)** infected with *C. difficile* (MOI 10; 21 hours), or **(c,d)** primed with LPS (2 hours) prior stimulation with recombinant TcdB for 16 hours. **(a,c)** Cell lysates and supernatant were collected for detection of IL-1β, caspase-1, caspase-8, GSDMD, N4BP1 and actin by Western blot. **(b,d)** IL-1β and IL-18 levels were analyzed from cell-free supernatants by Luminex. **(e,f)** Volcano plots showing genes differentially expressed in *C8^DA/DA^* BMDMs relative to WT BMDMs **(e)** infected with *C. difficile* or **(f)** stimulated with LPS representing two biological replicates. Data in **(a-d**) are representative of at least three independent experiments. **p<0.01, ***p<0.001, ****p<0.0001 by 2way-ANOVA.

### Caspase-8 is recruited to ASC speck and processed independently of FADD during Pyrin activation

Inflammasomes assemble into large molecular platforms, which is routinely tracked by detecting cytosolic ASC specks^44^. To determine whether caspase-8 is physically recruited to the inflammasome, we performed confocal microscopy on *C. difficile*-infected WT and *Casp1^−/−^* BMDMs to assess co-localization of caspase-8 and ASC specks. Unstimulated cells displayed diffused ASC and caspase-8 staining, as expected (Fig. S5a). Upon *C. difficile* infection, WT BMDMs exhibited robust ASC speck assembly as previously described following activation of the Pyrin inflammasome^21,23,24,45^. We observed ASC^+^Casp8^+^ specks in both WT and *Casp1^−/−^* BMDMs, but *Casp1^−/−^* cells displayed significantly increased frequency of ASC^+^Casp8^+^ specks compared to WT BMDMs (Fig. S5b). Notably, all ASC^+^Casp8^+^ specks in WT cells also contained caspase-1 foci (data not shown), indicating that caspase-8 recruitment to the inflammasome does not require caspase-1 and that caspase-8 most likely becomes more accessible to ASC recruitment in the absence of caspase-1. Finally, ASC speck formation following *C. difficile* infection was unaffected in *Ripk3^−/−^Casp8*^−/−^ BMDMs (Fig. S5c), further confirming that caspase-8 does not operate upstream of Pyrin assembly.

Inflammasome assembly is typically orchestrated through homotypic protein-protein interactions between functionally conserved domains. Caspase-8 recruitment to ASC during inflammasome activation has been proposed to occur via its tandem death effector domains (DEDs)^46,47^, yet ASC lacks a DED domain, suggesting that additional bridging molecules may mediate caspase-8 interaction with ASC. Notably, the adaptor protein FADD, which contains both a death domain (DD) and DED domain that recruits caspase-8 during extrinsic apoptosis, has been shown to colocalize with ASC specks and to be essential for caspase-8 processing during inflammasome activation^12,13^, but whether FADD is necessary for caspase-8 recruitment to ASC has not been formally addressed. Moreover, ASC itself comprises of a PYD and CARD domain^1^. Interestingly, the scaffolding protein RAIDD, which mediates activation of caspase-2 during genotoxic stress in the PIDDosome^48–50^, possesses a DD and CARD domain, positioning it as a potential link in a sequential recruitment cascade composed of ASC-RAIDD-FADD-caspase-8. To test this hypothetical assembly model (Fig. 4a), we first analyzed co-localization of caspase-8 and ASC in the absence of FADD. Because FADD deficiency also leads to RIPK3-mediated necroptosis and embryonic lethality akin to caspase-8 deficient mice^51^, we performed these experiments in *Ripk3^−/−^Fadd^−/−^* BMDMs. ASC^+^Casp8^+^ specks in *Ripk3^−/−^* BMDMs infected with *C. difficile* could be readily visualized, as expected (Fig. 4b,c). In addition, we could also detect co-localization of FADD within ASC specks in *Ripk3^−/−^* BMDMs (Fig. S6a). Surprisingly, *Ripk3^−/−^Fadd^−/−^* BMDMs had comparable frequency of ASC^+^Casp8^+^ specks as those in *Ripk3^−/−^* cells (Fig. 4b,c), indicating that FADD is not required for caspase-8 recruitment to the Pyrin inflammasome. Unexpectedly, FADD deficiency also had no impact on cleavage of caspase-8 (Fig. 4d). Interestingly, however, we observed impaired cleavage of caspase-1, GSDMD, and maturation of IL-1β in *Ripk3^−/−^Fadd^−/−^* BMDMs (Fig. 4d). Processed caspase-8 p18 in the absence of FADD further failed to cleave N4BP1 (Fig. 4d), indicating that caspase-8 processing and caspase-8 catalytic activity toward this substrate are uncoupled, and that FADD is required for the latter. Because FADD deficiency had no impact on caspase-8 recruitment to ASC specks (Fig. 4c,d), it is unlikely that RAIDD is required for this process. Indeed, caspase-8 recruitment to ASC specks was unaffected in *Raidd^−/−^* BMDMs infected with *C. difficile* (Fig. S6b), and Pyrin-dependent responses occurred normally (Fig. 4e). Collectively, these data show that FADD is dispensable for both recruitment and processing of caspase-8 at the ASC speck yet is required for caspase-8 activity toward its substrates and, consequently, for optimal caspase-1 activation. The absence of a requirement for RAIDD and FADD in caspase-8 recruitment to ASC is thus consistent with caspase-8 engaging ASC directly through heterotypic protein-protein interaction.

**Figure 4.**
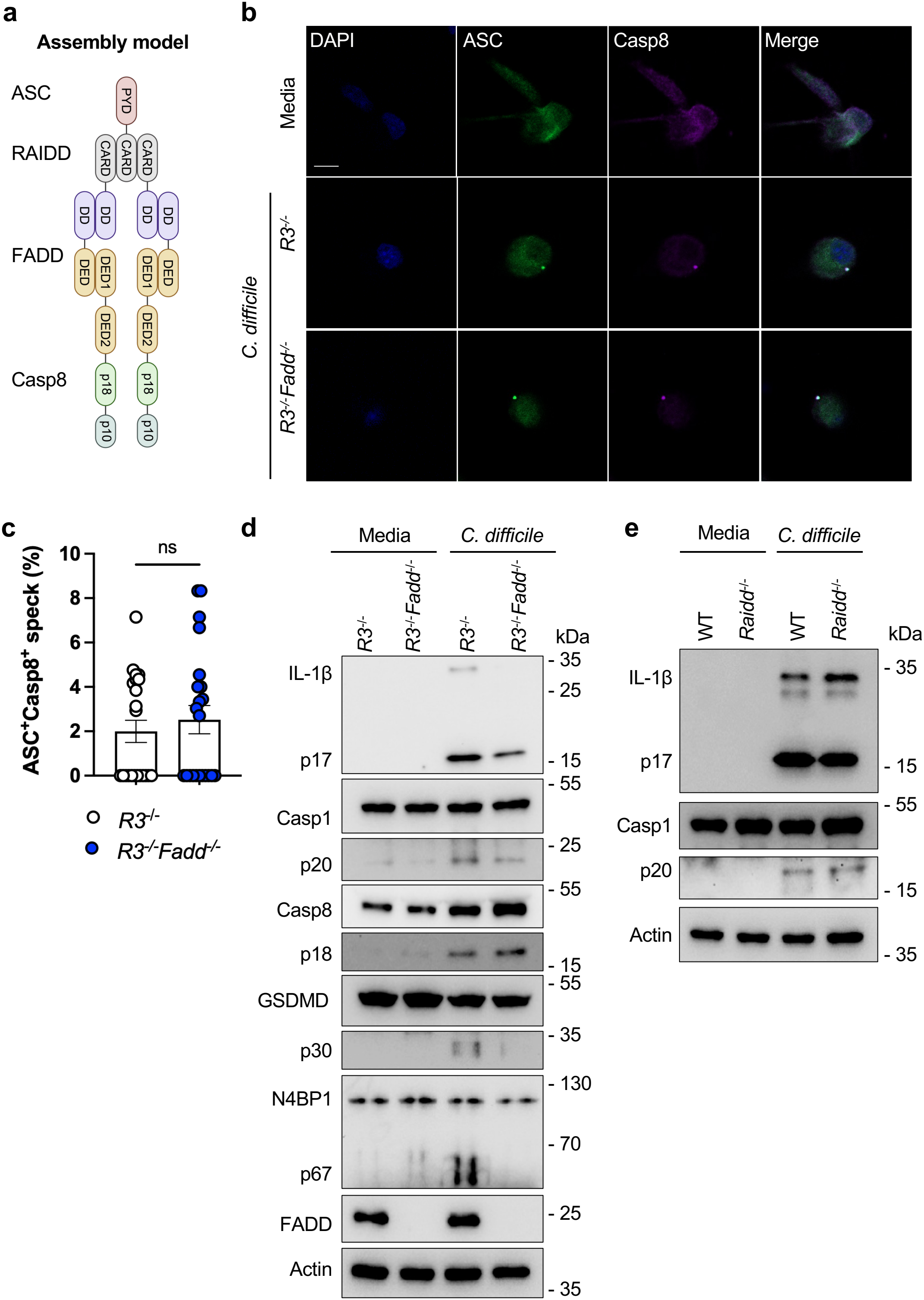
Caspase-8 is recruited to the ASC speck during Pyrin activation. BMDMs were infected with *C. difficile* (MOI 10) for 21 hours. **(a)** Schematic of hypothetical model of caspase-8 recruitment to ASC specks. ASC: PYD-CARD, RAIDD: CARD-DD, FADD: DD-DED, caspase-8: DED1-DED2. **(b)** Representative micrographs of ASC speck and caspase-8 in *Ripk3^−/−^* (*R3^−/−^*) and *Ripk3^−/−^Fadd^−/−^* (*R3^−/−^Fadd^−/−^*) BMDMs, depicting DAPI (blue), ASC (green), caspase-8 (purple) and merged channels (scale bar, 15 µm). **(c)** Quantification of ASC and caspase-8 colocalization from (a). **(d,e)** Cell lysates and supernatant from **(d)** *R3^−/−^Fadd^−/−^* and **(e)** *Raidd^−/−^* were collected for detection of proteins by Western blot. Data are representative of at least three (b-d) or two (e) independent experiments.

### Caspase-8 serves as a backup mechanism for Pyrin-mediated cell death

Inflammasome activation is canonically coupled to pyroptosis, a form of lytic cell death executed through gasdermins-mediated pore formation^6^. To investigate the role of caspase-8 in Pyrin-mediated cell death, we monitored *C. difficile*-induced cytotoxicity in real time using uptake of the impermeable dye propidium iodide (PI) as a readout of plasma membrane permeabilization. Cell death was entirely dependent on both Pyrin and ASC because *Mefv^−/−^* and *Asc^−/−^* BMDMs were completely devoid of PI signal compared to WT cells (Fig. 5a), demonstrating that cytotoxicity in these conditions occurs exclusively through activation of the Pyrin inflammasome. In agreement with our results showing residual Pyrin-dependent responses in *Casp1^−/−^* BMDMs, we observed these cells retained their ability to undergo cell death, although with delayed kinetics relative to WT cells (Fig. 5a), indicating that caspase-1 is the primary executioner of Pyrin-driven pyroptosis. Because we observed caspase-8-mediated responses in *Casp1^−/−^* BMDMs and due to its involvement in cell death regulation^52^, we sought to dissect the contribution of caspase-8 to Pyrin-induced cell death. *C. difficile*-infected WT and *Ripk3^−/−^* BMDMs displayed similar cell death rate and kinetics, while *Casp1^−/−^* BMDMs exhibited reduced and delayed cell death (Fig. 5b), as expected. Surprisingly, *Ripk3^−/−^Casp8*^−/−^ BMDMs died to the same extent as WT and *Ripk3^−/−^* cells with indistinguishable kinetics (Fig. 5b), indicating that neither RIPK3-dependent necroptosis nor caspase-8 meaningfully contribute to Pyrin-mediated cell death in the presence of caspase-1. These results suggest that even sub-optimal caspase-1 activation, as we observe in the absence of caspase-8, likely generates sufficient GSDMD N-terminal (GSDMD-NT) fragments to initiate pore formation (Fig. 2a,c). Indeed, few GSDMD-NT were shown to be required to permeabilize the plasma membrane to allow water and ion flux across membranes that precedes pyroptosis^53–55^. In stark contrast, *Ripk3^−/−^Casp1^−/−^Casp8*^−/−^ BMDMs were completely protected from cell death (Fig. 5b), similar to *Mefv^−/−^* and *Asc^−/−^* macrophages (Fig. 5a). Finally, *C. difficile* infection induced comparable cell death in WT and *Casp8^DA/DA^* BMDMs (Fig. 5c), as well as in *Ripk3^−/−^Fadd^−/−^* cells (Fig. S7a), further reinforcing that caspase-8 is dispensable for Pyrin-mediated cell death in the presence of caspase-1. To interrogate the role of full caspase-8 catalytic activity without the confounding effect of RIPK3 deficiency, we employed pharmacological inhibition of caspase-1 and caspase-8 during *C. difficile* infection in WT BMDMs with VX-765 and Z-IETD-fmk, respectively. Inhibition of caspase-1 led to reduced and delayed cell death kinetics, whereas caspase-8 blockade had no impact on cell death (Fig. S7b), similar to our observations in *Casp1^−/−^* and *Ripk3^−/−^Casp8*^−/−^ BMDMs. Surprisingly, simultaneous inhibition of caspase-1 and caspase-8 had minimal impact on cell death rate relative to vehicle-treated cells (Fig. S6b), contrasting our results obtained in *Ripk3^−/−^Casp1^−/−^Casp8*^−/−^ BMDMs. We speculate that in the absence of enzymatic activity of both caspase-1 and caspase-8, *C. difficile* infection may license RIPK3-dependent cell death that is otherwise masked in the absence of RIPK3. Together, these data reveal that Pyrin-driven cell death is sustained by redundant executioner pathways, with caspase-8 operating as a backup executioner of cell death specifically when caspase-1 is absent. Because *Casp1^−/−^* BMDMs fail to cleave GSDMD during Pyrin activation (Fig. 2), this suggests that in the absence of caspase-1, caspase-8 may promote cell death through caspase-3-mediated cleavage of GSDME^56^, and not by direct GSDMD cleavage as observed in other studies^57–59^. Moreover, in conditions where the catalytic activity of caspase-1 and caspase-8 are suppressed, an alternative cell death pathway is engaged.

**Figure 5.**
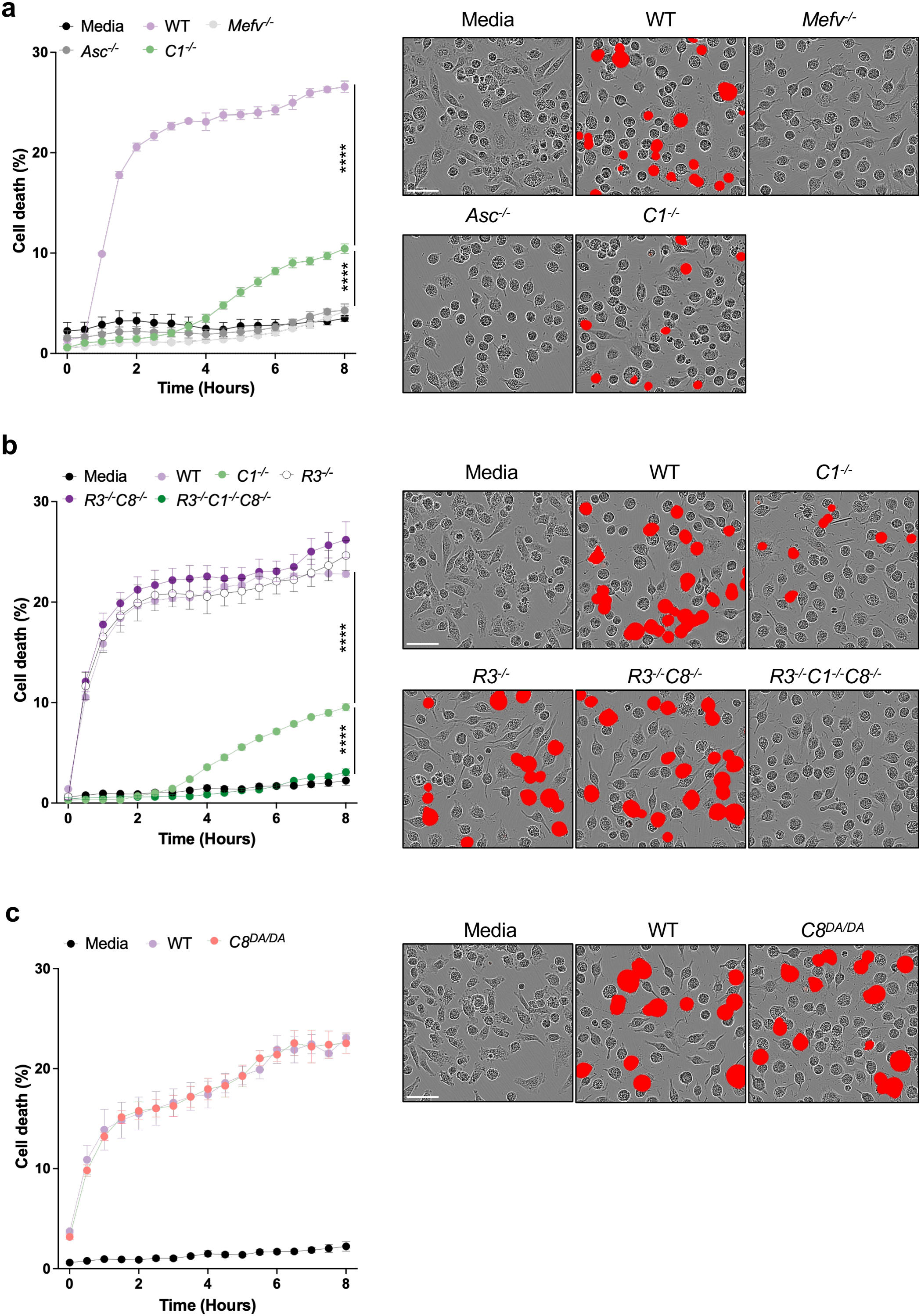
Caspase-8 serves as a backup mechanism for Pyrin-mediated cell death. BMDMs were infected with *C. difficile* (MOI 10) in media containing propidium iodide (PI) for quantification of cell death kinetics. **(a)** Cell death monitoring in WT, *Mefv^−/−^*, *Asc^−/−^* and *Casp1^−/−^* BMDMs. **(b)** Cell death monitoring in WT, *Casp1^−/−^* (*C1^−/−^*), *Ripk3^−/−^* (*R3^−/−^*), *Ripk3^−/−^Casp8^−/−^* (*R3^−/−^C8^−/−^*) and *Ripk3^−/−^Casp8^−/−^Casp1^−/−^* (*R3^−/−^C8^−/−^C1^−/−^*) BMDMs. **(c)** Cell death monitoring in WT and *Casp8^DA/DA^* (*C8^DA/DA^*) BMDMs. Each panel shows a representative picture including the brightfield and PI staining in red (scale bar 50 µm). Data are representative of at least three independent experiments. ****p<0.0001 by 2way-ANOVA.

### Impact of caspase-8 in Pyrin activation in human macrophages

Cell type and species-specific differences in pathogen recognition and immune activation are well documented^60–62^. To investigate whether the mechanisms uncovered here are conserved across species, we utilized primary human monocyte-derived macrophages (hMDMs) as a model. Unexpectedly, we found that inhibition of caspase-8 with Z-IETD-fmk treatment alone induced rapid cell death in hMDMs but not BMDMs, whereas caspase-1 inhibition with VX-765 had no toxic effect on neither BMDMs nor hMDMs (Fig. 6a). Inhibition of RIPK1 kinase activity with Nec-2 completely protected hMDMs from Z-IETD-fmk-induced cell death. Moreover, emricasan treatment also induced hMDM cell death that could be rescued with Nec-2 treatment (Fig. 6b). These data suggest that caspase-8 inhibition in hMDMs is sufficient to induce rapid RIPK1-dependent cell death. Thus, to interrogate the role of caspase-8 during *C. difficile* infection in hMDMs, we pretreated these cells with Nec-2 prior to caspase-8 inhibition to bypass cell death. Consistent with our results in BMDMs, *C. difficile* infection of hMDMs elicited substantial IL-1β and IL-18 secretion (Fig. 6c,d). Nec-2 treatment had a minimal but significant impact in IL-18 but not IL-1β secretion. Individual inhibition of caspase-1 with VX-765 or caspase-8 with Z-IETD-fmk significantly reduced, whereas combined blockade of caspase-1 and caspase-8, did not have that much additive effect (Fig. 6c,d), indicating that optimal cytokine processing during *C. difficile* infection requires both caspase-1 and caspase-8 in hMDMs, akin to what we observe in BMDMs. Collectively, these data suggest that both caspase-8 and caspase-1 act in concert to mediate optimal *C. difficile*-induced IL-1β and IL-18 release, establishing caspase-8 as a critical component of the Pyrin inflammasome across species.

**Figure 6.**
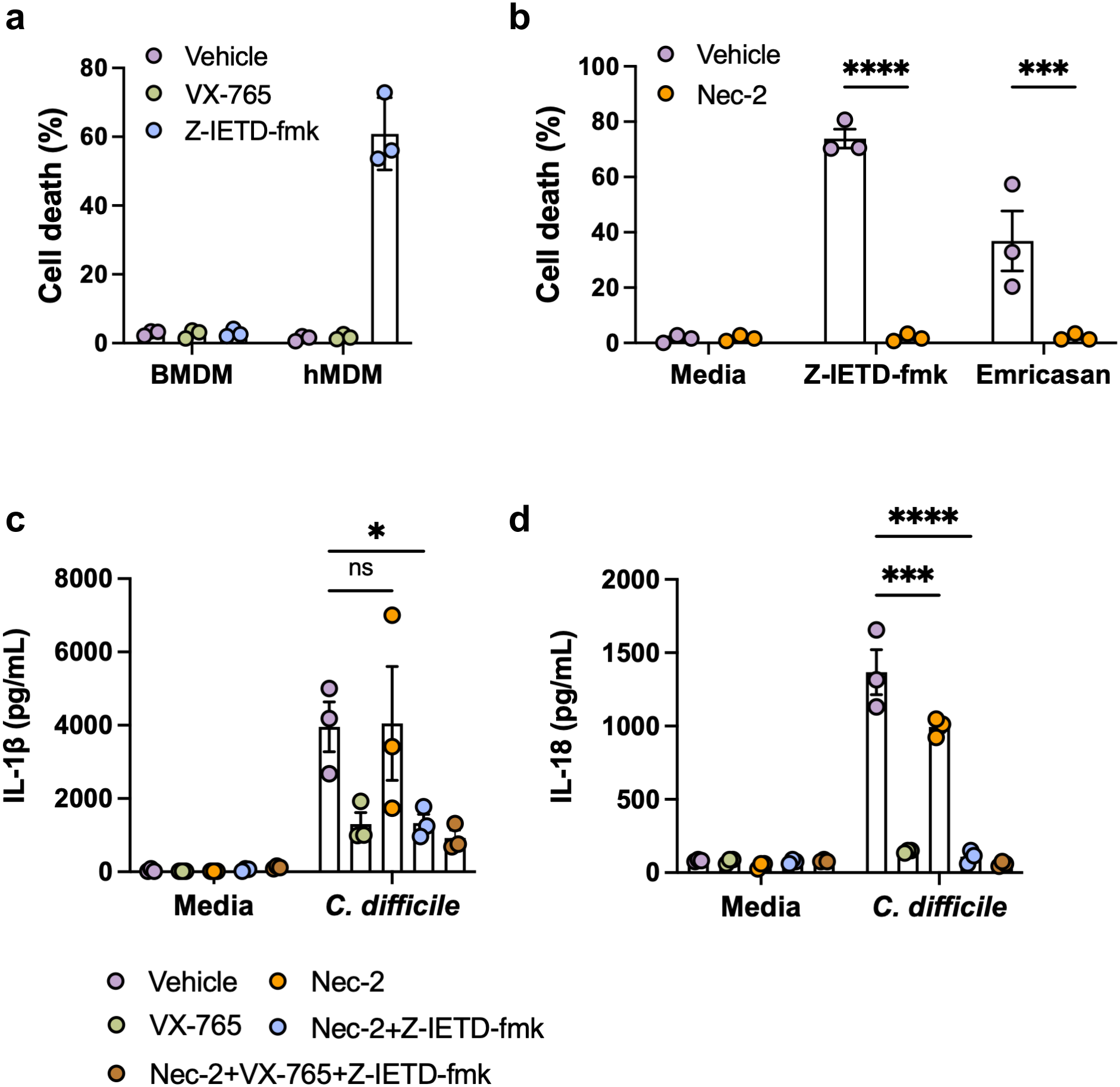
Role of caspase-8 in Pyrin activation in human macrophages. **(a)** Cell death quantification in BMDMs and hMDMs treated with VX-765 or Z-IETD-fmk (5 hours). **(b)** Cell death quantification in hMDMs pretreated for 30 minutes with necrostatin-2 (Nec-2) prior treatment with Z-IETD-fmk or emricasan. **(c,d)** Nec-2 pretreated hMDMs were incubated with VX-765, Z-IETD-fmk or VX-765+Z-IETD-fmk for 30 minutes followed by *C. difficile* infection (MOI 10; 21 hours). Cell-free supernatants were collected for detection of **(c)** IL-1β and **(d)** IL-18 by Luminex. Data are representative of at least three independent experiments with different donors. ****p<0.0001 by 2way-ANOVA.

## Discussion

Caspase-8 has long been recognized as an apoptotic caspase, but recent studies suggest it plays a prominent role in regulating the plasticity across the cell death modes apoptosis, pyroptosis and necroptosis^63,64^. Activation of caspase-8 has been observed during inflammasome activation, where it is recruited to ASC specks and drives apoptosis and IL-1β processing when caspase-1 is absent or inhibited. In this context caspase-8 operates in parallel with caspase-1. Our results position caspase-8 as a crucial component of the Pyrin inflammasome. Loss of caspase-8, its autoprocessing or full catalytic activity reduced caspase-1 cleavage and processing of the caspase-1 substrates IL-1β, IL-18 and GSDMD, indicating that caspase-8 promotes optimal caspase-1 activation during Pyrin activation. Notably, caspase-8 could also minimally contribute to processing of IL-1β but not IL-18 and GSDMD in the absence of caspase-1.

How caspase-8 is recruited to ASC specks has remained controversial. Caspase-8 engages upstream partners through its tandem DED domains, whereas ASC contains a PYD and a CARD domain. While some studies indicate that ASC directly binds to caspase-8 via its PYD domain^11,46^, others suggest that FADD links caspase-8 to ASC on the basis of its colocalization with ASC specks and its requirement for caspase-8 processing^12,13^. We found that FADD is dispensable for caspase-8 recruitment to ASC and, unexpectedly, also for caspase-8 processing. Despite this, caspase-8 failed to cleave N4BP1 in the absence of FADD, and caspase-1 activation and processing of its substrates were impaired. Thus, caspase-8 processing and caspase-8 activity are differentially regulated. Our finding that caspase-8 is recruited to ASC specks independently of FADD is consistent with the observation that non-cleavable caspase-8 co-precipitates with ASC in intestinal epithelial cells lacking FADD^65^, although it contrasts with the reduced ASC oligomerization and speck formation reported in FADD-deficient macrophages following activation of the NLRP3 inflammasome^13^. Sensor identity, genetic background and the readout used all differ between these studies, and whether FADD contributes to ASC speck assembly in a sensor-specific manner remains to be defined. The surprising finding that FADD is dispensable for processing but important for activation of caspase-8 is not reconciled by current models of caspase-8 activation, in which autoprocessing within a DED-containing platform yields an active enzyme. One possibility is that FADD promotes a functional dimer interface that proximity-driven cleavage within the ASC speck fails to achieve. Alternatively, because cFLIP recruitment is FADD-dependent^66,67^, the loss of N4BP1 cleavage may reflect the absence of the caspase-8/cFLIP heterodimer and not a requirement for FADD in directly regulating caspase-8 activity. Distinguishing between these possibilities will require assessment of cFLIP recruitment in the absence of FADD. Moreover, because RAIDD and FADD ablation failed to prevent caspase-8 recruitment to ASC specks, we excluded the possibility of a sequential ASC-RAIDD-FADD-caspase-8 assembly model. Our data are thus consistent with a model in which caspase-8 directly engages ASC through heterotypic interactions, as previously suggested^46^.

Caspase-8 has been shown to be dispensable for caspase-1 cleavage upon activation of the NLRP1b and NLRC4 inflammasomes^20^, likely because these sensors engage caspase-1 through direct CARD-CARD interactions without a requirement for ASC^18,19^. On the other hand, the PYD-based sensors AIM2, NLRP3 and Pyrin strictly depend on the adaptor ASC for activation^1^. A previous study showed that FADD and caspase-8 act upstream of NLRP3 assembly to activate caspase-1^13^, but owing to the requirement of NLRP3 transcriptional licensing that is mediated by FADD-caspase-8 it is challenging to uncouple transcription from activation role. We showed that Pyrin expression is unaffected by the loss of caspase-8, thus serving as a suitable study model to investigate the role of caspase-8 in PYD-based inflammasome sensors. Whether caspase-8 contributes similarly to AIM2 inflammasome activation remains to be investigated.

The mechanism by which caspase-8 promotes optimal caspase-1 activation remains undefined. Caspase-8 could directly cleave caspase-1, stabilize the inflammasome complex to favor caspase-1 proximity-induced activation, or act on an intermediate unidentified substrate. Our data do not distinguish among these possibilities, but we speculate that caspase-8 facilitates caspase-1 autocleavage. We show that caspase-8 autoprocessing contributes to caspase-1 activation, because processing of IL-18 and cleavage of GSDMD, which is generated exclusively by caspase-1 in this setting, were reduced in *Casp8^DA/DA^* macrophages alongside IL-1β maturation. Future reconstitution studies of caspase-8-deficient macrophages with WT or catalytically inactive caspase-8 mutants that retain the DED scaffold domains while eliminating proteolytic activity, will be required to fully separate the catalytic and scaffolding contributions of caspase-8 to Pyrin activation.

Remarkably, caspase-8 did not contribute to cell death in the presence of caspase-1 but its role became apparent in the absence of caspase-1. Sub-optimal activity of caspase-1 in caspase-8-deficient macrophages likely generates enough GSDMD-NT to permeabilize the plasma membrane to ions and small molecules, which is sufficient to initiate the osmotic changes that precede cell lysis^7,54,55,68^. Our results also exclude a role for caspase-8 in mediating cleavage of GSDMD during Pyrin activation, in contrast to what has been described following pharmacological or pathogen-mediated TAK1 inhibition^57,69^. Furthermore, in conditions of TAK1 inhibition, caspase-8 is activated independently of inflammasomes, and instead requires RIPK1 and FADD, highlighting crucial differences on how caspase-8 activation is regulated depending on the initial trigger. The residual cell death observed in the absence of caspase-1 is likely mediated by caspase-8-induced caspase-3 activation and subsequent GSDME cleavage^56^, although this remains to be determined. Notably, ablation of both caspase-1 and caspase-8 in RIPK3-deficient macrophages conferred complete protection from cell death, whereas combined chemical inhibition of caspase-1 and caspase-8 in RIPK3-sufficient cells failed to phenocopy gene-targeted cells. Importantly, caspase-1 inhibition mirrored the death kinetics observed in caspase-1-deficient cells. Collectively, these data suggest a potential role for caspase-8 scaffolding function or RIPK3 in promoting cell death in the absence of caspase-1. Of note, a previous study showed that expression of catalytic inactive caspase-8 in macrophages is sufficient to induce inflammasome assembly through ASC^63^, but how this process is regulated and its importance in inflammatory settings remains to be elucidated.

Does caspase-8 regulate Pyrin activation across species? While addressing this question, we unexpectedly noticed that caspase-8 inhibition was sufficient to induce cell death in human but not mouse primary macrophages. Because caspase-8 restrains necroptotic cell death, we reasoned that human macrophages were undergoing necroptosis following caspase-8 inhibition. Indeed, inhibition of RIPK1 kinase activity completely protected human macrophages from caspase-8 inhibition-induced cell death. Why human but not mouse macrophages are sensitive to acute caspase-8 inhibition in the absence of other signals in the same conditions is unknown and warrants further study. We therefore leveraged RIPK1 kinase activity inhibition to bypass necroptosis and interrogate the role of caspase-8 during *C. difficile* infection. Interestingly, inhibition of caspase-1 or caspase-8 diminished IL-1β and IL-18 secretion. Because IL-18 maturation was strictly caspase-1-dependent in mouse macrophages, the reduction in IL-18 upon caspase-8 inhibition is most consistent with caspase-8 promoting optimal caspase-1 activation in human macrophages akin to our observations in mouse macrophages.

In summary, we have identified caspase-8 as an integral component of the Pyrin inflammasome in both mouse and human macrophages, where it promotes optimal caspase-1 activation. Importantly, we find that caspase-8 recruitment and activation within ASC specks are separable events governed by distinct requirements. Future studies should define whether FADD and caspase-8 are general regulators of PYD-based inflammasome sensors and their physiological relevance for host responses during exposure to sterile danger signals and microbes.

## Methods

### Primary cells

C57BL6/J (JAX stock #000664) and *Casp8^D387A/D387A^* (*Casp8^DA/DA^*)^43^ mice have been described. Bone marrow progenitors isolated from the femurs and tibias of 8-12 week-old WT, *Mefv^−/−^*^23^*, Asc^−/−^*^17^*, Casp1^−/−^*^24^*, Casp1^−/−^Casp11^−/−^*^70^*, Ripk3^−/−^*^32^*, Ripk3^−/−^Casp8^−/−^*^32^*, Ripk3^−/−^Casp1^−/−^Casp8^−/−^*^12^, *Ripk3^−/−^Fadd^−/−^*^51^, and *Raidd^−/−^*^71^ mice were used for in vitro experiments. Live animals were housed in individually ventilated cages and were maintained in specific pathogen-free at Northeastern University accredited facilities with free access to standard rodent chow and water, with a controlled 12 h light-dark cycle. All procedures involving mice were performed with approved protocols from Northeastern Institutional Animal Care and Use Committee (IACUC) under permission number 24-0414R.

### Mouse Bone Marrow-Derived Macrophages (BMDMs) Differentiation

Bone marrow progenitors were cultured in 10 cm non-TC-treated petri dishes (Fisher Scientific) for 7 days in RPMI (GIBCO) supplemented with 10% HI-FBS (GIBCO), 100 U/mL penicillin (Cytiva), 100 µg/mL streptomycin (Cytiva), and 20% L929 fibroblast (gift from J.S.A. Perry)-conditioned media (L-cell conditioned media). Following differentiation, BMDMs were harvested by incubation with cold PBS (Cytiva) containing 5 mM EDTA (Invitrogen) and gentle pipetting or scraping to detach cells, then replated for downstream infection assays at 0.25 × 10⁶ cells/well in 24-well plates or 0.5 × 10⁵ cells/well in 96-well plates. Cells were allowed to rest and re-adhere overnight prior to stimulation.

### Isolation and Culture of Primary Human Monocyte-Derived Macrophages (hMDMs)

Peripheral blood mononuclear cells (PBMCs) were isolated from whole blood of healthy donors by density gradient centrifugation using Ficoll-Paque (Cytiva). CD14^+^ monocytes were isolated from extracted PBMCs by positive immunomagnetic selection using the MojoSort Human CD14 Selection Kit (BioLegend). Isolated monocytes were plated directly at 0.25 × 10⁶ cells/well in 24-well plates or 0.5 × 10⁵ cells/well in 96-well plates and allowed to differentiate into hMDMs in situ over 7 days in RPMI 1640 supplemented with 10% HI-FBS, 100 U/mL penicillin (Cytiva), 100 µg/mL streptomycin (Cytiva), and 50 ng/mL recombinant human M-CSF (Biolegend). hMDMs were used for experiments between days 7-8 of differentiation without a separate harvest/replating step.

### Reagents and Stimulation

For all stimulations not involving infection with *C. difficile*, cells were primed with LPS (500 ng/mL, Invivogen) for 2 hours prior stimulation. BMDMs were stimulated with recombinant TcdA (200 ng/mL, List Laboratories) or recombinant TcdB (200 ng/mL, gift from M. Dong) for 16 hours. For *C. difficile* infection, BMDMs were infected at multiplicity of infection (MOI) 10 and hMDMs infected at MOI 1 for 21 hours in antibiotic-free media. In some experiments, cells were pre-treated with Z-IETD-fmk (30 µM, MedChemExpress), VX-765 (30 µM, Apexbio), emricasan (3 µM, Apexbio), or Necrostatin-2 (30 µM, MedChemExpress) for 30 minutes prior stimulation.

### C. difficile culture

All bacterial culture was performed in an anaerobic chamber (Coy Labs) until moment of infection. *C. difficile* strain VPI 10463 was obtained from ATCC (43255), and grown at 37°C under anaerobic conditions (5% H₂, 5% CO₂, 90% N₂), streaked on brain heart infusion (BHI; Becton Dickson) agar and cultured in reduced BHI broth supplemented with 0.45 µm-filtered 0.03% L-cysteine (Thermo Fisher Scientific) and 0.1% sodium taurocholate (Thermo Fisher Scientific) prior to infections. Single colonies of *C. difficile* were used to inoculate 3 mL of BHI broth, and overnight cultures were sub-diluted 1:5 on the morning of infection and grown to OD_600_ 0.7-1.0 prior to use at MOI 10 for pBMDMs and MOI 1 for hMDMs.

### Western Blot Analysis

Cell lysates were prepared in 1X NuPage LDS sample buffer (Thermo Fisher Scientific) supplemented with 1% β-mercaptoethanol (Thermo Fisher Scientific) and 1X Protease Inhibitor Cocktail (ApexBio) and heated at 95°C for 5 minutes prior to electrophoresis. Equal volumes of lysate were loaded onto 4-20% Novex Tris-Glycine Plus WedgeWell precast SDS-PAGE gels (Thermo Fisher Scientific) and electrophoresed in 1x Tris-Glycine SDS running buffer (Boston BioProducts) at 130V using a Bio-Rad PowerPac Basic power supply until the dye front reached the bottom of the gel (90 minutes). Proteins were transferred to 0.2-µm nitrocellulose membranes using the Trans-Blot Turbo Transfer System (Bio-Rad) with the Trans-Blot Turbo Transfer Kit (Bio-Rad) according to the manufacturer’s protocol. Following transfer, membranes were blocked in 5% non-fat dry milk (Hoosier Hill Farm) in Tris-buffered saline (KD Medical) with 0.05% Tween-20 (CHEM-IMPEX) (TBST) for 1 hour at room temperature with gentle agitation. Membranes were incubated overnight at 4°C with primary antibodies diluted in TBST: anti-caspase-1 (1:1000, A43682304, AdipoGen), anti-cleaved caspase-8 (1:1000, 8592S, Cell Signaling), anti-IL-1β (1:1000, GTX74034, GeneTex), anti-GSDMD (1:1000, 39754, Cell Signaling), anti-N4BP1 (1:1000, ab133610, Abcam), anti-FADD (1:1000, ADI-AAM-212, Enzo) and anti-β-actin-HRP (1:5000, A00730100, GenScript). Following three washes with TBST (5 minutes each), membranes were incubated with HRP-conjugated secondary antibodies (1:5000, Jackson Laboratories) diluted in TBST for 1 hour at room temperature. After three additional TBST washes, bands were detected using SuperSignal West Pico PLUS Chemiluminescent Substrate (Thermo Fisher Scientific) and imaged using a Bio-Rad ChemiDoc imaging system.

### Cytokine Analysis

Cytokine levels in cell culture supernatants were measured using ProcartaPlex Mouse Cytokine Multiplex Immunoassay kits (Invitrogen/Thermo Fisher Scientific) or ProcartaPlex Human Cytokine Multiplex Immunoassay kits (Invitrogen/Thermo Fisher Scientific) according to the manufacturer’s instructions unless otherwise specified. The multiplex panels included some or all IL-1β, IL-6, TNF-α, and IL-18 simplex kits. Briefly, cell culture supernatant samples were thawed and incubated with capture antibody-conjugated magnetic beads (0.5X concentration for mouse, 1X concentration for human) overnight at 4°C with shaking at 70RPM. For all assays, the test plates were washed in 1X Bioplex Wash Buffer using the BioPlex Pro Wash Station Plate Washer at every wash step. Following washing, detection antibodies (0.5X concentration for mouse, 1X concentration for human) were added and incubated for 1 h at room temperature shaking at 70RPM, followed by streptavidin-phycoerythrin (PE) incubation (1X in BioPlex Wash Buffer) for 30 min at room temperature shaking at 70RPM. Plates were finally washed, resuspended in BioPlex Wash Buffer, and analyzed on a Luminex 200 instrument (Luminex Corporation). A minimum of 100 beads per analyte were acquired. Standard curves were generated using 4-parameter logistic (4-PL) curve fitting, and cytokine concentrations were calculated using xPONENT software. All results are expressed as pg/mL.

### Immunofluorescence Microscopy

BMDMs were seeded onto 18mm microscope glass coverslips (Fisher) and infected with *C. difficile* at MOI of 10 for 16 hours. Cells were then fixed in 4% paraformaldehyde (PFA; Thermo Fisher Scientific) in phosphate-buffered saline (PBS) for 10 minutes at room temperature and washed three times with PBS for 5 minutes each. Cells were permeabilized with 0.1% Triton X-100 in PBS for 10 minutes at room temperature and washed three times with PBS for 5 minutes each. Samples were blocked with 1% bovine serum albumin (BSA) in PBS for 1 hour at room temperature. After aspiration of the blocking solution, cells were incubated overnight at 4°C with primary antibodies against FADD (1:200, ADI-AAM-212, Enzo), caspase-8 (1:200, ALX-804-447, Enzo), or ASC (1:200, AG-25B-0006, AdipoGen), diluted in blocking buffer. Cells were washed three times with PBS for 5 minutes each and incubated for 1 hour at room temperature, protected from light, with anti-rat Alexa Fluor 647 (1:500, A21247, Invitrogen), anti-mouse Alexa Fluor 568 (1:500, A11004, Invitrogen), or anti-rabbit Alexa Fluor 488 (1:500, A11008, Invitrogen) diluted in blocking buffer. After three further washes with PBS, nuclei were counterstained with 4’,6-diamidino-2-phenylindole (DAPI; 1 µg/mL) in PBS. Coverslips were mounted cell-side down onto superfrost glass slides (Fisher) with ProLong Gold Antifade Mountant (Thermo Fisher Scientific). Images were acquired at the Northeastern University’s Institute for Chemical Imaging of Living Systems (CILS) using a Zeiss LSM800 confocal microscope with a Plan-Apochromat 40×/1.4 oil objective. Colocalization of caspase-8 within ASC specks were manually quantified and normalized to the total amount of cells in each field with Fiji.

### Bulk RNA Sequencing

BMDMs from the indicated genotypes were stimulated with LPS (Invivogen, 500 ng/mL) or infected with *C. difficile* as described, and lysed directly in DNA/RNA Shield (Zymo Research). Lysates were stored at room temperature and submitted to Plasmidsaurus (Eugene, OR) for RNA extraction, library preparation, sequencing, and primary analysis. RNA-seq libraries were generated using a 3′ end counting approach with unique molecular identifier (UMI) tagging and sequenced on an Illumina NovaSeq platform, yielding around 20 million reads per sample. Reads were quality-checked using FastQC (v0.12.1) and filtered using fastp (v0.24.0) with a minimum Phred quality score of 15 and a minimum read length of 50 bp. Filtered reads were aligned to the mouse reference genome (GRCm39) using STAR (v2.7.11), with 78 to 90% of reads mapping uniquely, and were sorted using samtools (v1.22.1) and deduplicated by UMI using UMIcollapse (v1.1.0). Alignment quality was assessed using RSeQC (v5.0.4) and Qualimap (v2.3) and summarized using MultiQC (v1.32). Gene-level counts were generated using featureCounts (Subread v2.1.1) with strand-specific counting of reads overlapping exons and 3′ UTRs. Counts were normalized by the trimmed mean of M-values method, and lowly expressed genes were removed using the filterByExpr function with default parameters. Differential gene expression analysis was performed using edgeR (v4.0.16). Differentially expressed genes were defined using a threshold of |log2FC| > 1 and P < 0.05. Volcano plots were generated using ggplot2 (v4.0.2) and ggrepel (v0.9.8) in R (v4.5.2).

### Incucyte Live-Cell Imaging of Cell Death

BMDMs and hMDMs were seeded in 96-well plates at 0.5 x 10^6^ cells/mL (100 µL; 50,000 cells/well) and allowed to adhere overnight incubating at 37°C 5% CO_2_ prior to stimulation. Cells were stimulated with live *C. difficile* diluted in complete culture media without antibiotics. Where indicated, cells were pre-treated for 30 minutes with VX765, Z-IETD-fmk, emricasan, necrostatin-2 or with vehicle (DMSO, matched volume, ≤0.1% v/v), prior to stimulation. Propidium iodide (PI; 1 µg/mL) was added to the media containing DMSO or the treatments prior to its addition to wells, to minimize well-to-well variation in dye concentration. Plates were scanned every half-hour using a Sartorius IncuCyte S1X live-cell analysis system in phase-contrast and red fluorescence channels. For the red fluorescent channel, Top-Hat segmentation was used to identify PI-positive nuclei with a threshold RCU of 0.5, and edge sensitivity turned down to –30. For the phase-contrast channel, ‘Classic Confluence’ Segmentation was used with a ‘Background’ adjustment, and a 50 µM^2^ minimum area filter was chosen to distinguish cells from background debris. For both channels, in ‘Cleanup’, Hole Fill was set to 100 µM^2^ to ensure only whole cells were counted as objects. Cell death was quantified as PI-positive red object count over phase contrast object count, per well, using Sartorius Basic Analyzer and Microsoft Excel. Data are presented as the percentage of PI-positive red objects over phase contrast objects, over time and displayed as mean ± SEM, with statistical significance determined by two-way ANOVA. Microsoft Excel was used for analysis and GraphPad Prism was used to graph the data.

### Statistical Analysis

Statistical analysis was performed using GraphPad Prism 11.0 software. Data are shown as mean ± SD. The data were compared with the 2way ANOVA for in vitro studies. P < 0.05 was considered statistically significant; *P < 0.05, **P < 0.01, ***P < 0.001, and ****P < 0.0001.

### Data Availability

Raw and processed bulk RNA-seq data was deposited in the NCBI Gene Expression Omnibus (GEO) repository under accession number GSE336747. Data from previous studies (GSE86922 and GSE148066) were analyzed for use in Fig. S2.

## Acknowledgements

We thank T.-D. Kanneganti (St. Jude Children’s Hospital) and A. Villunger (Innsbruck Medical University) for generous supply of bone marrow from mutant mice, and M. Dong (Harvard Medical School) for providing recombinant TcdB. We thank the Institute for Chemical Imaging of Living Systems (RRID:SCR_022681) at Northeastern University for consultation and imaging support. Some figures and schematics were generated using a commercial version of Biorender. This work was supported by Northeastern University start-up funds to P.H.V.S.

## Author Contributions

P.H.V.S. and D.L. conceived and designed the study. D.L. and C.K. performed most experiments. K.D. and J.R.B. helped with experiments in the initial stages of the study. P.H.V.S., D.L., and C.K. analyzed the data. P.H.V.S. and D.L. wrote the manuscript with input from all authors. P.H.V.S. supervised the study.

## References

1. Broz, P. & Dixit, V. M. Inflammasomes: Mechanism of assembly, regulation and signalling. Nature Reviews Immunology https://doi.org/10.1038/nri.2016.58 (2016) doi:10.1038/nri.2016.58.

2. Martinon, F., Burns, K. & Tschopp, J. The Inflammasome: A Molecular Platform Triggering Activation of Inflammatory Caspases and Processing of proIL-β. Molecular Cell 10, 417–426 (2002).

3. Shi, J. et al. Cleavage of GSDMD by inflammatory caspases determines pyroptotic cell death. Nature https://doi.org/10.1038/nature15514 (2015) doi:10.1038/nature15514.

4. Kayagaki, N. et al. Caspase-11 cleaves gasdermin D for non-canonical inflammasome signalling. Nature https://doi.org/10.1038/nature15541 (2015) doi:10.1038/nature15541.

5. Cao, A. & Kagan, J. C. Gasdermin Pore Forming Activities that Promote Inflammation from Living and Dead Cells. Journal of Molecular Biology 434, 167427 (2022).

6. Broz, P., Pelegrín, P. & Shao, F. The gasdermins, a protein family executing cell death and inflammation. Nat Rev Immunol 20, 143–157 (2020).

7. Heilig, R. et al. The Gasdermin-D pore acts as a conduit for IL-1β secretion in mice. European Journal of Immunology 48, 584–592 (2018).

8. Vande Walle, L., et al. Single-cell analysis reveals cell death as driver of NLRP3-mediated secretion of IL-1β in human monocytes. Nat Immunol 26, 2148–2158 (2025).

9. Saavedra, P. H. V., Demon, D., Van Gorp, H. & Lamkanfi, M. Protective and detrimental roles of inflammasomes in disease. Semin Immunopathol 37, 313–322 (2015).

10. Man, S. M. et al. Salmonella Infection Induces Recruitment of Caspase-8 to the Inflammasome To Modulate IL-1β Production. J Immunol 191, 5239–5246 (2013).

11. Sagulenko, V. et al. AIM2 and NLRP3 inflammasomes activate both apoptotic and pyroptotic death pathways via ASC. Cell Death Differ 20, 1149–1160 (2013).

12. Opdenbosch, N. V. et al. Caspase-1 Engagement and TLR-Induced c-FLIP Expression Suppress ASC/Caspase-8-Dependent Apoptosis by Inflammasome Sensors NLRP1b and NLRC4. Cell Reports 21, 3427–3444 (2017).

13. Gurung, P. et al. FADD and Caspase-8 Mediate Priming and Activation of the Canonical and Noncanonical Nlrp3 Inflammasomes. J Immunol 192, 1835–1846 (2014).

14. Schneider, K. S. et al. The Inflammasome Drives GSDMD-Independent Secondary Pyroptosis and IL-1 Release in the Absence of Caspase-1 Protease Activity. Cell Reports 21, 3846–3859 (2017).

15. Rauch, I. et al. NAIP-NLRC4 Inflammasomes Coordinate Intestinal Epithelial Cell Expulsion with Eicosanoid and IL-18 Release via Activation of Caspase-1 and –8. Immunity 46, 649–659 (2017).

16. Mascarenhas, D. P. A. et al. Inhibition of caspase-1 or gasdermin-D enable caspase-8 activation in the Naip5/NLRC4/ASC inflammasome. PLOS Pathogens 13, e1006502 (2017).

17. Mariathasan, S. et al. Differential activation of the inflammasome by caspase-1 adaptors ASC and Ipaf. Nature 430, 213–218 (2004).

18. Broz, P., Moltke, J. von, Jones, J. W., Vance, R. E. & Monack, D. M. Differential Requirement for Caspase-1 Autoproteolysis in Pathogen-Induced Cell Death and Cytokine Processing. Cell Host & Microbe 8, 471–483 (2010).

19. Van Opdenbosch, N. et al. Activation of the NLRP1b inflammasome independently of ASC-mediated caspase-1 autoproteolysis and speck formation. Nat Commun 5, 3209 (2014).

20. Vasconcelos, N. M. de et al. An Apoptotic Caspase Network Safeguards Cell Death Induction in Pyroptotic Macrophages. Cell Reports 32, (2020).

21. Xu, H. et al. Innate immune sensing of bacterial modifications of Rho GTPases by the Pyrin inflammasome. Nature https://doi.org/10.1038/nature13449 (2014) doi:10.1038/nature13449.

22. Park, Y. H., Wood, G., Kastner, D. L. & Chae, J. J. Pyrin inflammasome activation and RhoA signaling in the autoinflammatory diseases FMF and HIDS. Nat Immunol 17, 914–921 (2016).

23. Ratner, D. et al. The Yersinia pestis Effector YopM Inhibits Pyrin Inflammasome Activation. PLOS Pathogens 12, e1006035 (2016).

24. Van Gorp, H. et al. Familial Mediterranean fever mutations lift the obligatory requirement for microtubules in Pyrin inflammasome activation. Proceedings of the National Academy of Sciences 113, 14384–14389 (2016).

25. Gao, W., Yang, J., Liu, W., Wang, Y. & Shao, F. Site-specific phosphorylation and microtubule dynamics control Pyrin inflammasome activation. Proceedings of the National Academy of Sciences 113, E4857–E4866 (2016).

26. Moriwaki, K., Bertin, J., Gough, P. J. & Chan, F. K.-M. A RIPK3–Caspase 8 Complex Mediates Atypical Pro–IL-1β Processing. J Immunol 194, 1938–1944 (2015).

27. Bossaller, L. et al. Cutting Edge: FAS (CD95) Mediates Noncanonical IL-1β and IL-18 Maturation via Caspase-8 in an RIP3-Independent Manner. J Immunol 189, 5508–5512 (2012).

28. Gringhuis, S. I. et al. Dectin-1 is an extracellular pathogen sensor for the induction and processing of IL-1β via a noncanonical caspase-8 inflammasome. Nat Immunol 13, 246–254 (2012).

29. Maelfait, J. et al. Stimulation of Toll-like receptor 3 and 4 induces interleukin-1β maturation by caspase-8. J Exp Med 205, 1967–1973 (2008).

30. Pierini, R. et al. AIM2/ASC triggers caspase-8-dependent apoptosis in Francisella-infected caspase-1-deficient macrophages. Cell Death Differ 19, 1709–1721 (2012).

31. Varfolomeev, E. E. et al. Targeted Disruption of the Mouse Caspase 8 Gene Ablates Cell Death Induction by the TNF Receptors, Fas/Apo1, and DR3 and Is Lethal Prenatally. Immunity 9, 267–276 (1998).

32. Oberst, A. et al. Catalytic activity of the caspase-8–FLIPL complex inhibits RIPK3-dependent necrosis. Nature 471, 363–367 (2011).

33. Kaiser, W. J. et al. RIP3 mediates the embryonic lethality of caspase-8-deficient mice. Nature 471, 368–372 (2011).

34. Gitlin, A. D. et al. Integration of innate immune signalling by caspase-8 cleavage of N4BP1. Nature 587, 275–280 (2020).

35. Philip, N. H. et al. Activity of Uncleaved Caspase-8 Controls Anti-bacterial Immune Defense and TLR-Induced Cytokine Production Independent of Cell Death. PLOS Pathogens 12, e1005910 (2016).

36. Bauernfeind, F. G. et al. Cutting Edge: NF-κB Activating Pattern Recognition and Cytokine Receptors License NLRP3 Inflammasome Activation by Regulating NLRP3 Expression. J Immunol 183, 787–791 (2009).

37. Keller, N., Mareš, J., Zerbe, O. & Grütter, M. G. Structural and Biochemical Studies on Procaspase-8: New Insights on Initiator Caspase Activation. Structure 17, 438–448 (2009).

38. Oberst, A. et al. Inducible Dimerization and Inducible Cleavage Reveal a Requirement for Both Processes in Caspase-8 Activation*. Journal of Biological Chemistry 285, 16632–16642 (2010).

39. Pop, C. et al. FLIPL induces caspase 8 activity in the absence of interdomain caspase 8 cleavage and alters substrate specificity. Biochem J 433, 447–457 (2011).

40. Yu, J. W., Jeffrey, P. D. & Shi, Y. Mechanism of procaspase-8 activation by c-FLIPL. Proceedings of the National Academy of Sciences 106, 8169–8174 (2009).

41. Newton, K. et al. cFLIP suppresses caspase-1– and MLKL-independent perinatal lethality driven by auto-processing impaired caspase-8 D387A. Cell Death Differ 1–11 (2025) doi:10.1038/s41418-025-01650-0.

42. Newton, K. et al. Cleavage of RIPK1 by caspase-8 is crucial for limiting apoptosis and necroptosis. Nature 574, 428–431 (2019).

43. Wang, Y. et al. Cutting Edge: Caspase-8 Is a Linchpin in Caspase-3 and Gasdermin D Activation to Control Cell Death, Cytokine Release, and Host Defense during Influenza A Virus Infection. J Immunol 207, 2411–2416 (2021).

44. Stutz, A., Horvath, G. L., Monks, B. G. & Latz, E. ASC speck formation as a readout for inflammasome activation. Methods Mol Biol 1040, 91–101 (2013).

45. Masters, S. L. et al. Familial autoinflammation with neutrophilic dermatosis reveals a regulatory mechanism of pyrin activation. Science Translational Medicine 8, 332ra45–332ra45 (2016).

46. Vajjhala, P. R. et al. The Inflammasome Adaptor ASC Induces Procaspase-8 Death Effector Domain Filaments *. Journal of Biological Chemistry 290, 29217–29230 (2015).

47. Kumar, S. P. et al. Evolutionary and Functional Analysis of Caspase-8 and ASC Interactions to Drive Lytic Cell Death, PANoptosis. Mol Biol Evol 42, msaf096 (2025).

48. Park, H. H. & Wu, H. Crystal Structure of RAIDD Death Domain Implicates Potential Mechanism of PIDDosome Assembly. Journal of Molecular Biology 357, 358–364 (2006).

49. Lamkanfi, M., Vande Walle, L., Eichin, F. & Villunger, A. Comparative insights into the apoptosome, inflammasomes and PIDDosome. Nat Rev Immunol 1–16 (2026) doi:10.1038/s41577-026-01304-3.

50. Tinel, A. & Tschopp, J. The PIDDosome, a Protein Complex Implicated in Activation of Caspase-2 in Response to Genotoxic Stress. Science 304, 843–846 (2004).

51. Dillon, C. P. et al. Survival Function of the FADD-CASPASE-8-cFLIPL Complex. Cell Reports 1, 401–407 (2012).

52. Orning, P. & Lien, E. Multiple roles of caspase-8 in cell death, inflammation, and innate immunity. J Leukoc Biol. 109, 121–141 (2021).

53. Chen, X. et al. Pyroptosis is driven by non-selective gasdermin-D pore and its morphology is different from MLKL channel-mediated necroptosis. Cell Res 26, 1007–1020 (2016).

54. de Vasconcelos, N. M., Van Opdenbosch, N., Van Gorp, H., Parthoens, E. & Lamkanfi, M. Single-cell analysis of pyroptosis dynamics reveals conserved GSDMD-mediated subcellular events that precede plasma membrane rupture. Cell Death Differ 26, 146–161 (2019).

55. Schaefer, S. L. & Hummer, G. Sublytic gasdermin-D pores captured in atomistic molecular simulations. eLife 11, e81432 (2022).

56. Wang, Y. et al. Chemotherapy drugs induce pyroptosis through caspase-3 cleavage of a gasdermin. Nature 547, 99–103 (2017).

57. Orning, P. et al. Pathogen blockade of TAK1 triggers caspase-8–dependent cleavage of gasdermin D and cell death. Science 362, 1064–1069 (2018).

58. Demarco, B. et al. Caspase-8–dependent gasdermin D cleavage promotes antimicrobial defense but confers susceptibility to TNF-induced lethality. Science Advances 6, eabc3465 (2020).

59. Sarhan, J. et al. Caspase-8 induces cleavage of gasdermin D to elicit pyroptosis during Yersinia infection. Proceedings of the National Academy of Sciences 115, E10888–E10897 (2018).

60. Kulkarni, M. et al. Human non-canonical inflammasomes activate CASP3 to limit intracellular Salmonella replication in macrophages. PLOS Pathogens 22, e1014178 (2026).

61. Nataraj, N. M., Sillas, R. G., Herrmann, B. I., Shin, S. & Brodsky, I. E. Blockade of IKK signaling induces RIPK1-independent apoptosis in human macrophages. PLOS Pathogens 20, e1012469 (2024).

62. Zhang, J., Brodsky, I. E. & Shin, S. Yersinia deploys type III-secreted effectors to evade caspase-4 inflammasome activation in human cells. mBio 14, e01310–23 (2023).

63. Fritsch, M. et al. Caspase-8 is the molecular switch for apoptosis, necroptosis and pyroptosis. Nature 575, 683–687 (2019).

64. Newton, K. et al. Activity of caspase-8 determines plasticity between cell death pathways. Nature 575, 679–682 (2019).

65. Tummers, B. et al. Caspase-8-Dependent Inflammatory Responses Are Controlled by Its Adaptor, FADD, and Necroptosis. Immunity 52, 994–1006.e8 (2020).

66. Hughes, M. A. et al. Co-operative and Hierarchical Binding of c-FLIP and Caspase-8: A Unified Model Defines How c-FLIP Isoforms Differentially Control Cell Fate. Molecular Cell 61, 834–849 (2016).

67. Irmler, M. et al. Inhibition of death receptor signals by cellular FLIP. Nature 388, 190–195 (1997).

68. Xia, S. et al. Gasdermin D pore structure reveals preferential release of mature interleukin-1. Nature 593, 607–611 (2021).

69. Philip, N. H. et al. Caspase-8 mediates caspase-1 processing and innate immune defense in response to bacterial blockade of NF-κB and MAPK signaling. Proceedings of the National Academy of Sciences 111, 7385–7390 (2014).

70. Kuida, K. et al. Altered Cytokine Export and Apoptosis in Mice Deficient in Interleukin-1β Converting Enzyme. Science 267, 2000–2003 (1995).

71. Manzl, C. et al. Caspase-2 activation in the absence of PIDDosome formation. J Cell Biol 185, 291–303 (2009).

