## Supplementary figures and images for "FADD and caspase-8 promote optimal activation of the Pyrin inflammasome"

### Supplementary figures

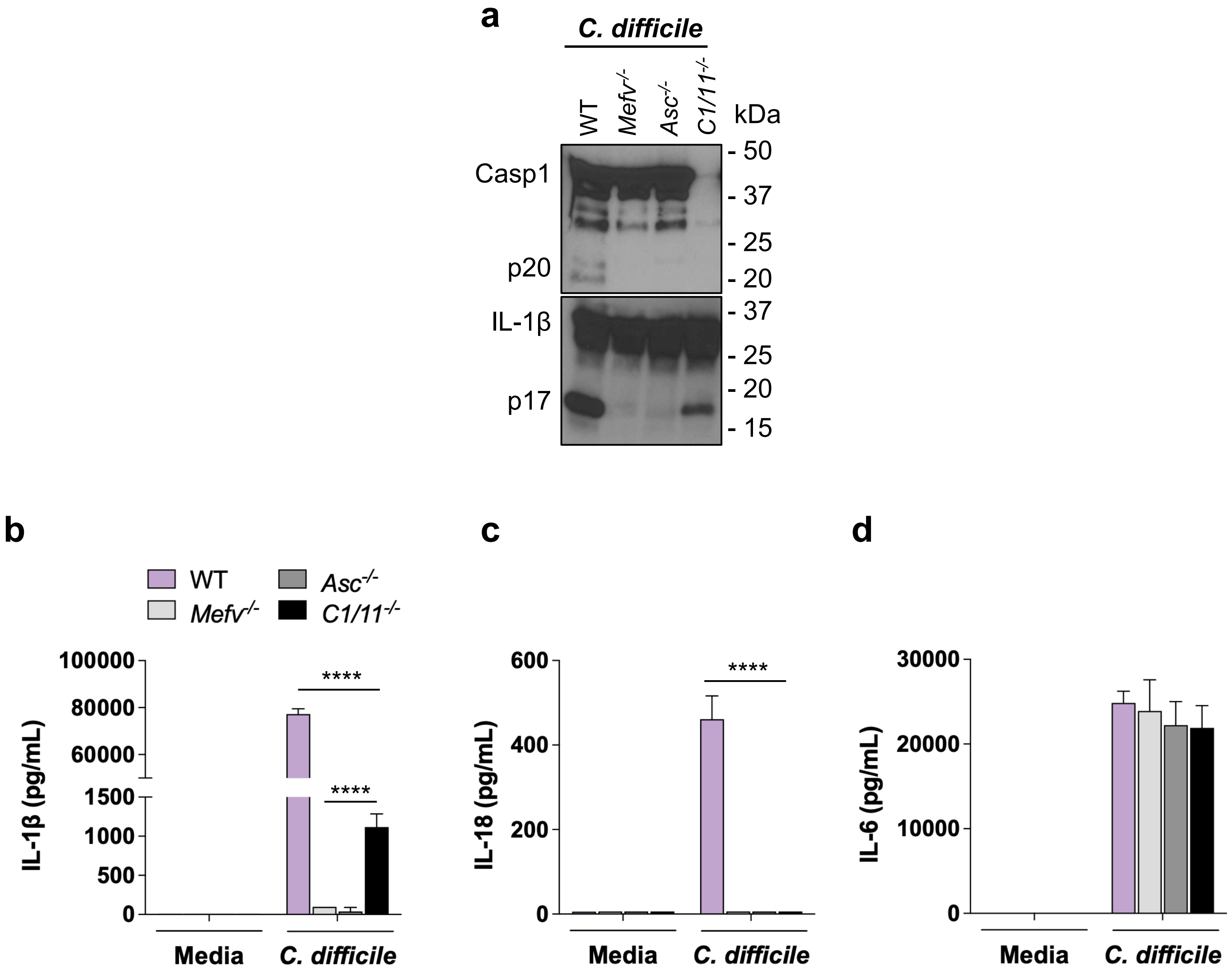

a
C. difficile
WT
$Mefv^{-/-}$
$Asc^{-/-}$
$C1/11^{-/-}$
kDa
Casp1
p20
- 50
- 37
- 25
- 20
IL-1β
p17
- 37
- 25
- 20
- 15
b
WT
$Mefv^{-/-}$
$Asc^{-/-}$
$C1/11^{-/-}$
IL-1β (pg/mL)
100000
80000
60000
1500
1000
500
0
****
****
Media
C. difficile
c
IL-18 (pg/mL)
600
400
200
0
****
Media
C. difficile
d
IL-6 (pg/mL)
30000
20000
10000
0
Media
C. difficile


**Fig. S1**

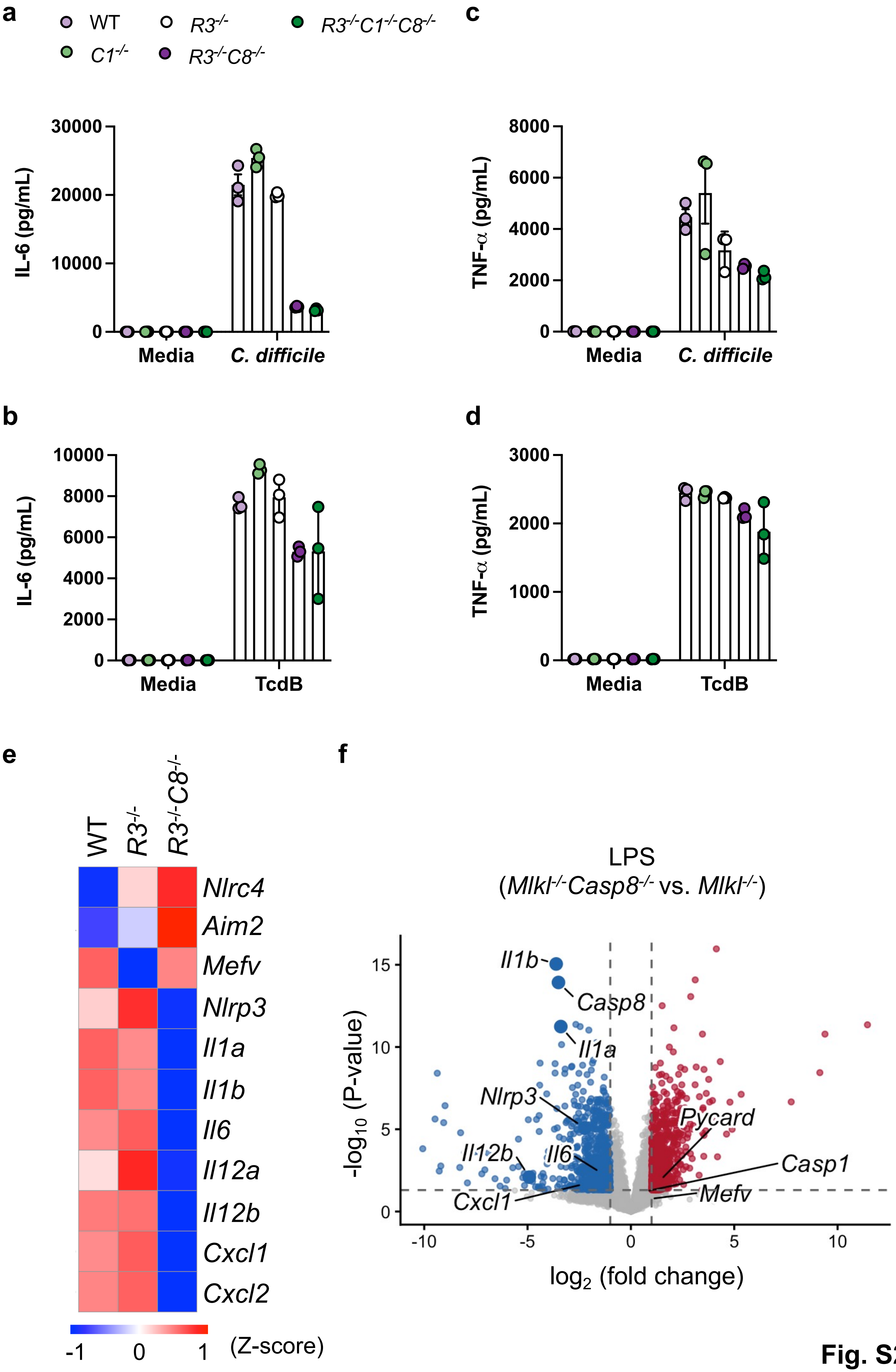

a
WT
$C1^{-/-}$
$R3^{-/-}$
$R3^{-/-}C8^{-/-}$
$R3^{-/-}C1^{-/-}C8^{-/-}$
IL-6 (pg/mL)
30000
20000
10000
0
Media
*C. difficile*
c
TNF-α (pg/mL)
8000
6000
4000
2000
0
Media
*C. difficile*
b
IL-6 (pg/mL)
10000
8000
6000
4000
2000
0
Media
TcdB
d
TNF-α (pg/mL)
3000
2000
1000
0
Media
TcdB
e
WT
$R3^{-/-}$
$R3^{-/-}C8^{-/-}$
*Nlrc4*
*Aim2*
*Mefv*
*Nlrp3*
*Il1a*
*Il1b*
*Il6*
*Il12a*
*Il12b*
*Cxcl1*
*Cxcl2*
-1
0
1
(Z-score)
f
LPS
($Mlkl^{-/-}Casp8^{-/-}$ vs. $Mlkl^{-/-}$)
$-\log_{10}$ (P-value)
15
10
5
0
*Il1b*
*Casp8*
*Il1a*
*Nlrp3*
*Il12b*
*Il6*
*Cxcl1*
*Pycard*
*Casp1*
*Mefv*
-10
-5
0
5
10
$\log_2$ (fold change)


**Fig. S2**

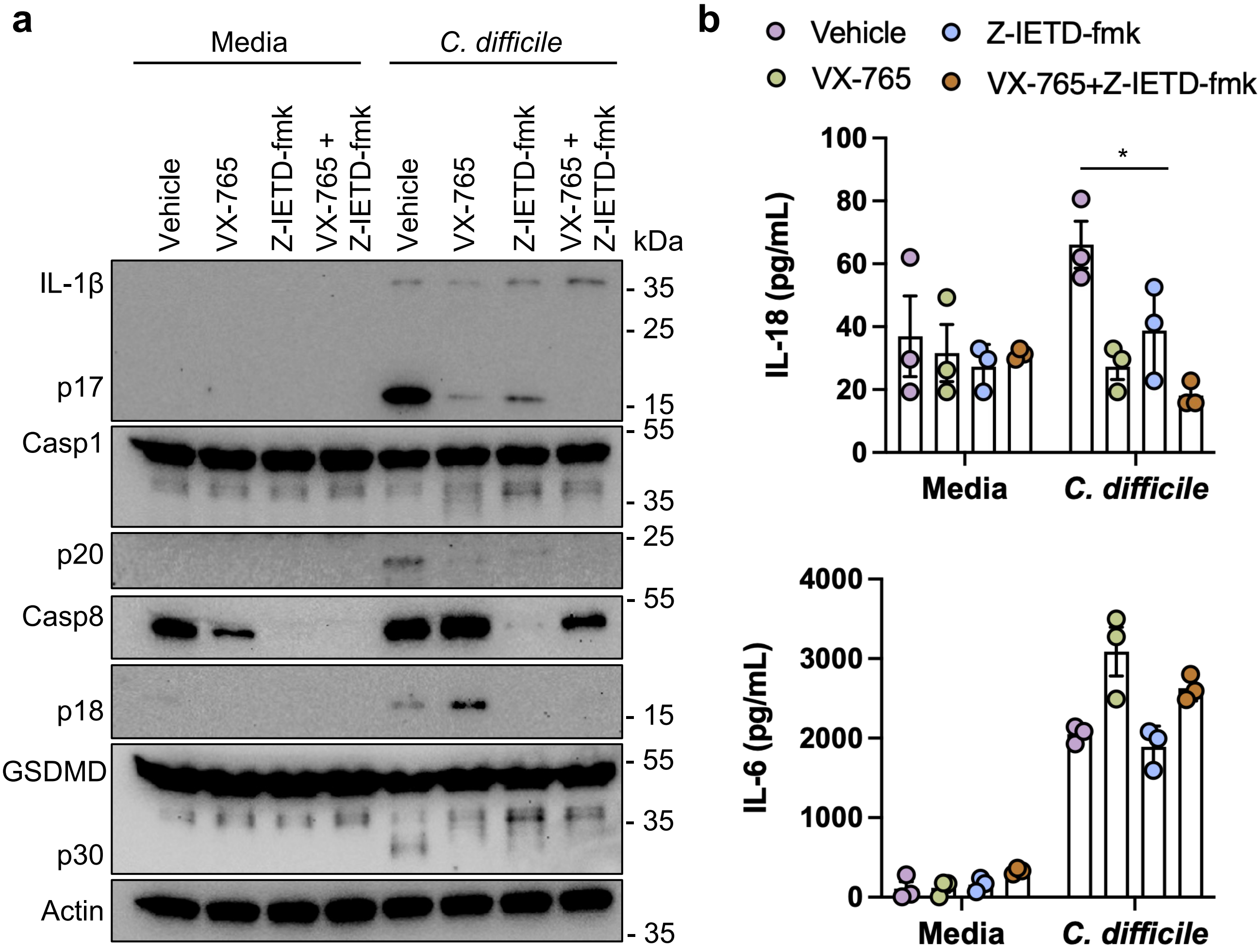

a
Media
C. difficile
Vehicle
VX-765
Z-IETD-fmk
VX-765 + Z-IETD-fmk
Vehicle
VX-765
Z-IETD-fmk
VX-765 + Z-IETD-fmk
kDa
IL-1β
- 35
- 25
p17
- 15
Casp1
- 55
- 35
p20
- 25
Casp8
- 55
p18
- 15
GSDMD
- 55
- 35
p30
Actin
- 35
b
Vehicle
VX-765
Z-IETD-fmk
VX-765+Z-IETD-fmk
IL-18 (pg/mL)
100
80
60
40
20
0
*
Media
C. difficile
IL-6 (pg/mL)
4000
3000
2000
1000
0
Media
C. difficile


**Fig. S3**

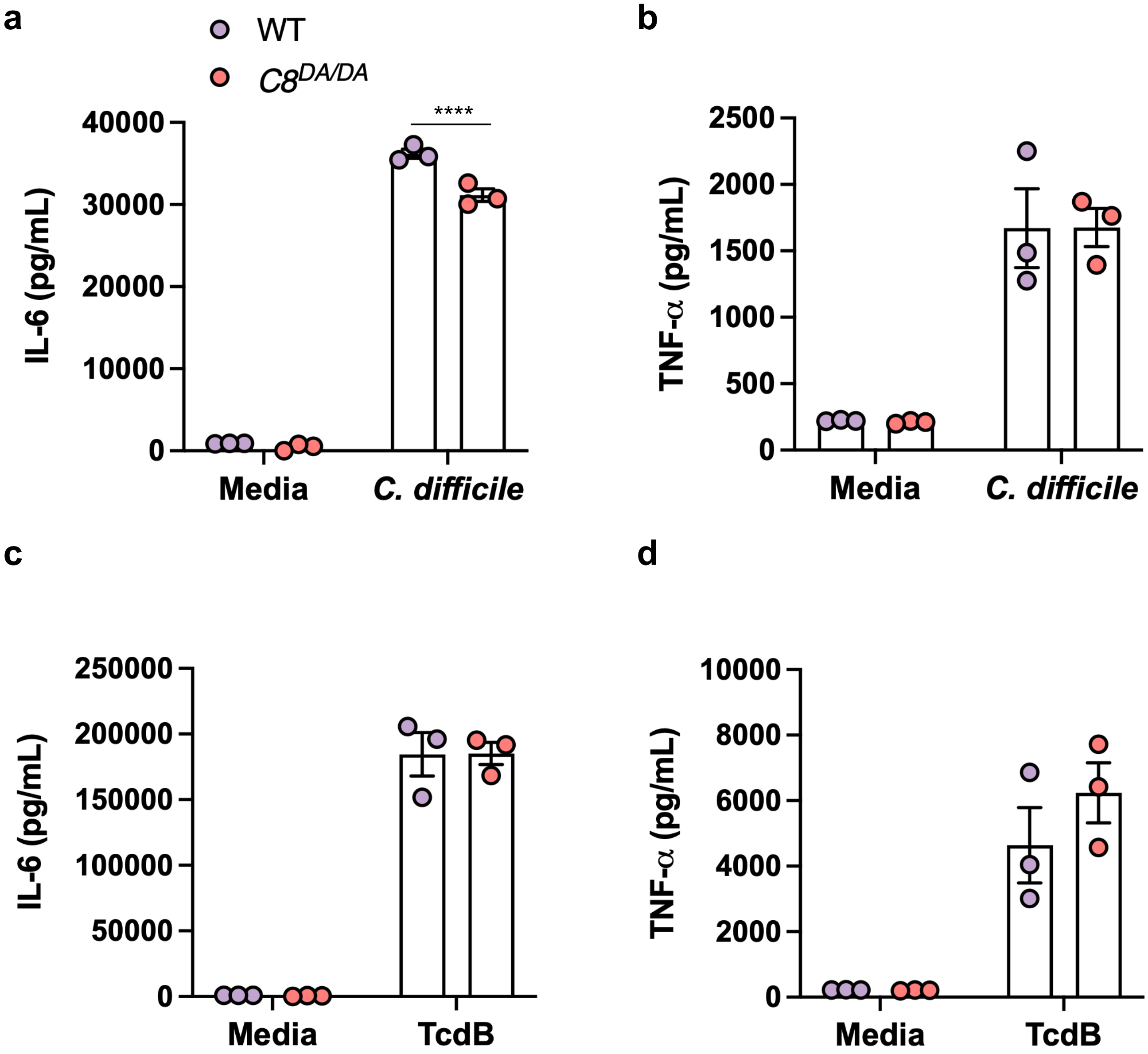

a
WT
$C8^{DA/DA}$
****
IL-6 (pg/mL)
40000
30000
20000
10000
0
Media
*C. difficile*
b
TNF-α (pg/mL)
2500
2000
1500
1000
500
0
Media
*C. difficile*
c
IL-6 (pg/mL)
250000
200000
150000
100000
50000
0
Media
TcdB
d
TNF-α (pg/mL)
10000
8000
6000
4000
2000
0
Media
TcdB


**Fig. S4**

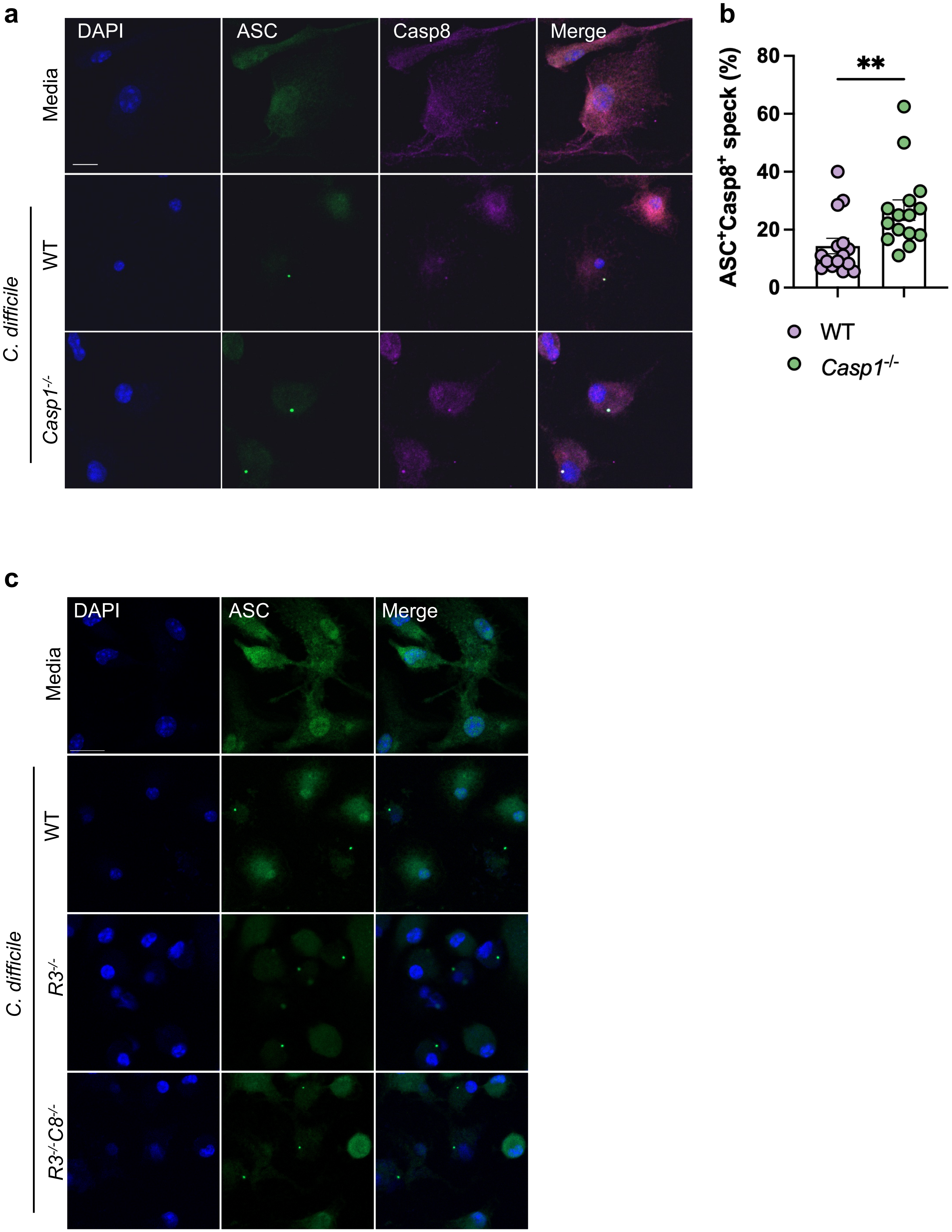

a
DAPI
ASC
Casp8
Merge
Media
C. difficile
WT
$Casp1^{-/-}$
b
$ASC^{+}Casp8^{+}$ speck (%)
80
60
40
20
0
**
WT
$Casp1^{-/-}$
c
DAPI
ASC
Merge
Media
C. difficile
WT
$R3^{-/-}$
$R3^{-/-}C8^{-/-}$


**Fig. S5**

**a**

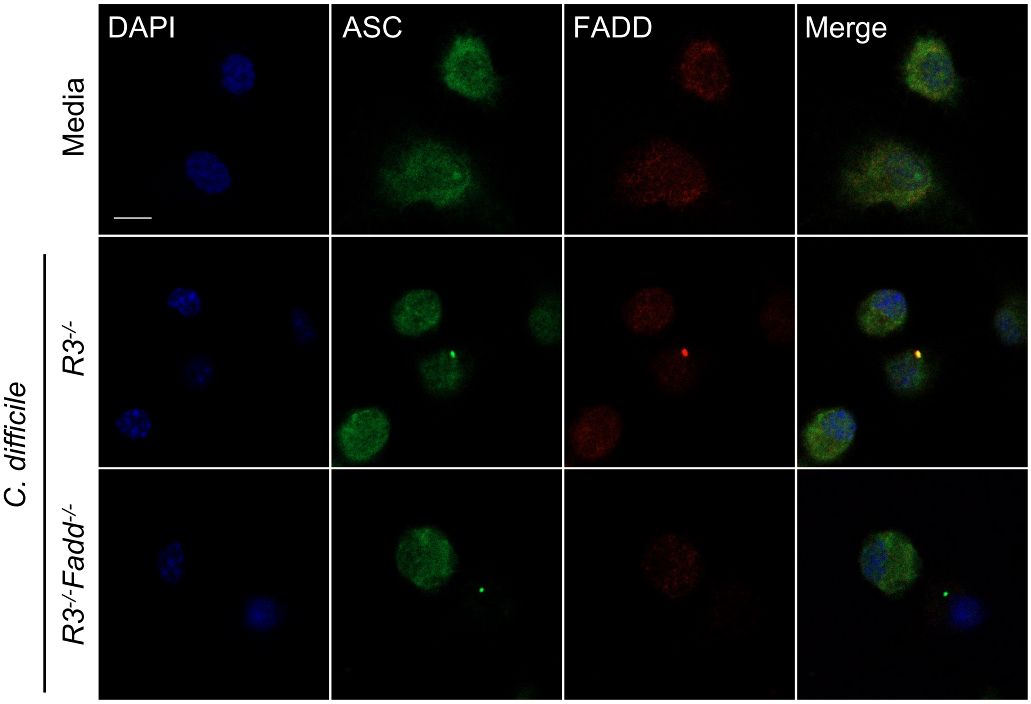

DAPI
ASC
FADD
Merge
Media
*C. difficile*
$R3^{-/-}$
$R3^{-/-}Fadd^{-/-}$


**b**

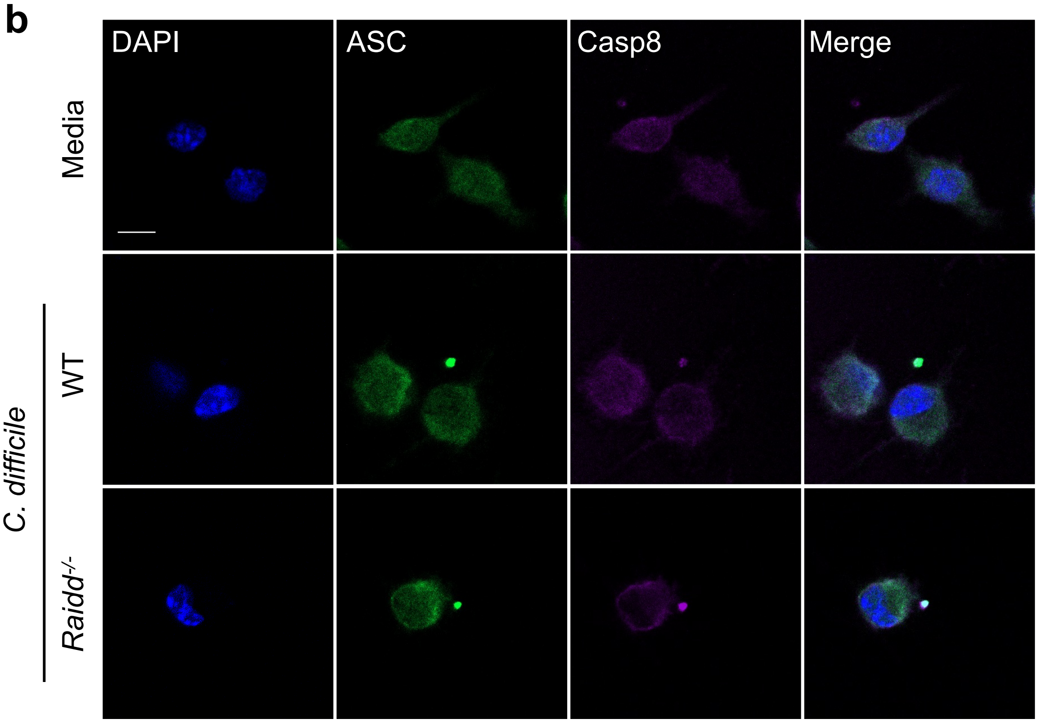

DAPI
ASC
Casp8
Merge
Media
*C. difficile*
WT
$Raidd^{-/-}$


**Fig. S6**

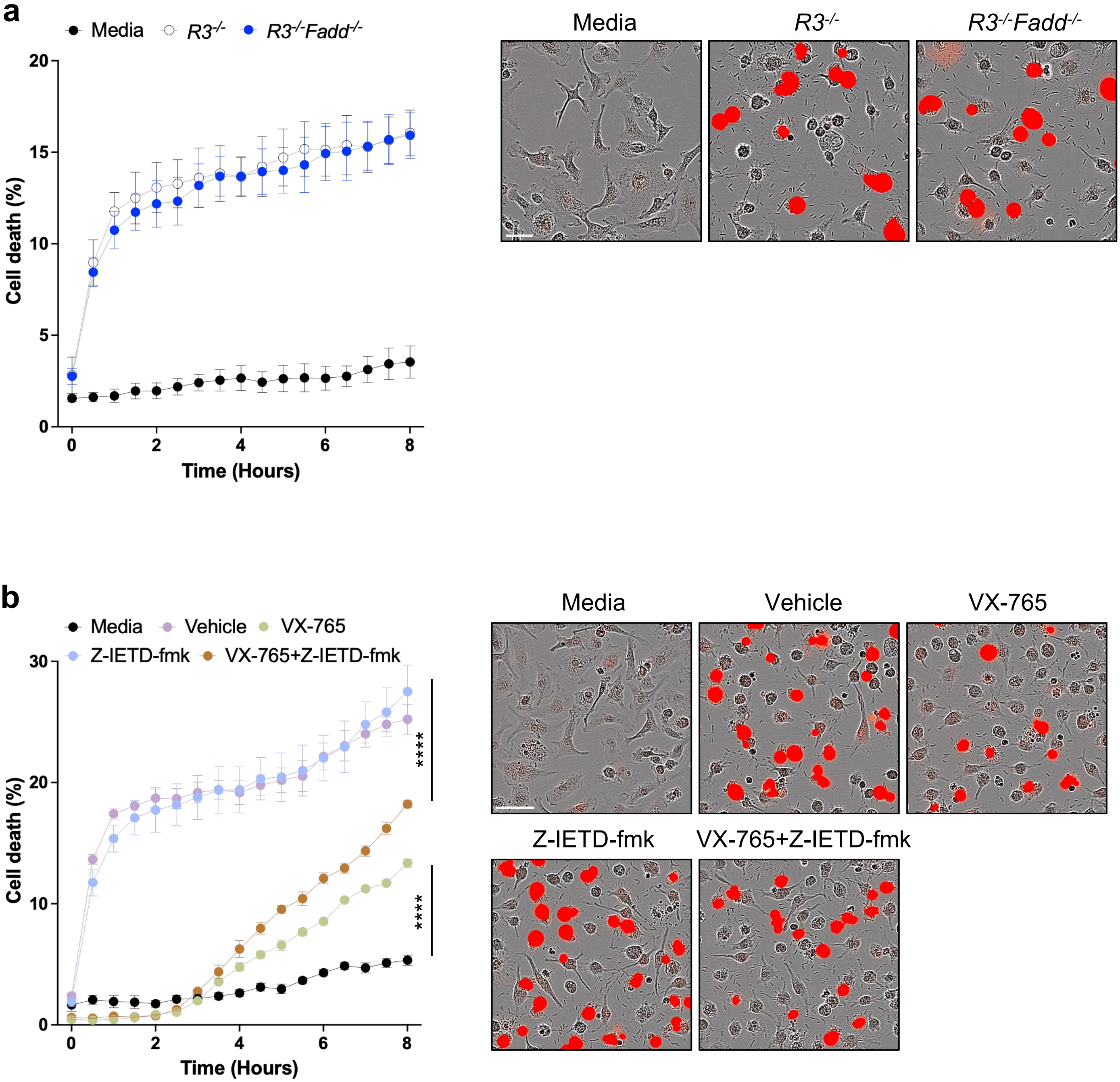

a
Media
$R3^{-/-}$
$R3^{-/-}Fadd^{-/-}$
Cell death (%)
20
15
10
5
0
0 2 4 6 8
Time (Hours)
Media
$R3^{-/-}$
$R3^{-/-}Fadd^{-/-}$
b
Media
Vehicle
VX-765
Z-IETD-fmk
VX-765+Z-IETD-fmk
Cell death (%)
30
20
10
0
0 2 4 6 8
Time (Hours)
****
****
Media
Vehicle
VX-765
Z-IETD-fmk
VX-765+Z-IETD-fmk


**Fig. S7**
