## Supplementary figures legends for "FADD and caspase-8 promote optimal activation of the Pyrin inflammasome"

**Supplementary Figure 1. Caspase-1-independent maturation of IL-1β during Pyrin activation.** BMDMs from WT, $Mefv^{-/-}$, $Asc^{-/-}$ and $Casp1^{-/-}$ mice were infected with *C. difficile* (MOI 10; 21 hours), followed by harvesting of cell lysates and supernatant. **(a)** Western blot analysis of caspase-1 and IL-1β. **(b-d)** Analysis of **(b)** IL-1β, **(c)** IL-18, and **(d)** IL-6 from cell-free supernatant by Luminex. Data are representative of at least three independent experiments. ****$p<0.0001$ by 2way-ANOVA.

**Supplementary Figure 2. Caspase-8 does not regulate *Mefv* expression.** BMDMs from WT, $Casp1^{-/-}$ ($C1^{-/-}$), $Ripk3^{-/-}$ ($R3^{-/-}$), $Ripk3^{-/-}Casp8^{-/-}$ ($R3^{-/-}C8^{-/-}$) and $Ripk3^{-/-}Casp8^{-/-}Casp1^{-/-}$ ($R3^{-/-}C8^{-/-}C1^{-/-}$) mice were **(a,c)** infected with *C. difficile* (MOI 10; 21 hours), or **(b,d)** primed with LPS (2 hours) prior stimulation with recombinant TcdB for 16 hours. **(a-d)** Cell-free and supernatant was collected for detection of IL-6 **(a,b)** and TNF-α **(c,d)** by Luminex. **(e)** Heatmap from RNA-seq of WT, $R3^{-/-}$ and $R3^{-/-}C8^{-/-}$ BMDMs stimulated with LPS. Data derived from public database (GSE86922). **(f)** Volcano plot showing differentially expressed genes from RNA-seq of $Mlkl^{-/-}$ and $Mlkl^{-/-}Casp8^{-/-}$ BMDMs stimulated with LPS. Data derived from public database (GSE148066). Data in **(a-d)** are representative of at least three independent experiments.

**Supplementary Figure 3. Chemical inhibition of caspase-8 impairs Pyrin activation.** BMDMs from WT mice were pre-treated with vehicle, VX-765, Z-IETD-fmk or VX-765 + Z-IETD-fmk for 30 minutes before being infected with *C. difficile* (MOI 10; 21 hours), followed by harvesting of cell lysates and supernatant. **(a)** Western blot analysis of IL-1β, caspase-1, caspase-8, and GSDMD. **(b)** Analysis of IL-18 and IL-6 from cell-free supernatant by Luminex. Data are representative of at least three independent experiments. *$p<0.05$ by 2way-ANOVA.

**Supplementary Figure 4. Caspase-8 autoprocessing does not contribute to inflammasome-independent cytokine production.** BMDMs from WT, and $Casp8^{DA/DA}$ ($C8^{DA/DA}$) mice were **(a,b)** infected with *C. difficile* (MOI 10; 21 hours), or **(c,d)** primed with LPS (2 hours) prior stimulation with recombinant TcdB for 16 hours. Cell-free supernatant was analyzed for IL-6 **(a,c)** and TNF-α **(b,d)** by Luminex. Data are representative of at least three independent experiments. ****$p<0.0001$ by 2way-ANOVA.

**Supplementary Figure 5. Caspase-8 is recruited to ASC specks but does not mediate Pyrin assembly.** BMDMs were infected with *C. difficile* (MOI 10) for 21 hours and processed for confocal microscopy. **(a)** Representative micrographs of ASC speck and caspase-8 in WT and $Casp1^{-/-}$ BMDMs, depicting DAPI (blue), ASC (green), caspase-8 (purple) and merged channels (scale bar, 15 µm). **(b)** Quantification of ASC and caspase-8 colocalization from (a). **(c)** Representative micrographs of ASC speck from WT, $Ripk3^{-/-}$ ($R3^{-/-}$) and $Ripk3^{-/-}Casp8^{-/-}$ ($R3^{-/-}C8^{-/-}$) BMDMs, depicting DAPI (blue), ASC (green), and merged channels (scale bar, 15 µm). Data are representative of at least three independent experiments. $**p<0.01$ by 2way-ANOVA.

**Supplementary Figure 6. FADD and RAIDD are dispensable for caspase-8 recruitment to ASC specks.** BMDMs were infected with *C. difficile* (MOI 10) for 21 hours and processed for confocal microscopy. **(a)** Representative micrographs of ASC speck and FADD from $Ripk3^{-/-}$ ($R3^{-/-}$) and $Ripk3^{-/-}Fadd^{-/-}$ ($R3^{-/-}Fadd^{-/-}$) BMDMs, depicting DAPI (blue), ASC (green), FADD (red) and merged channels (scale bar, 15 µm). **(b)** Representative micrographs of ASC speck in WT and $Raidd^{-/-}$ BMDMs, depicting DAPI (blue), ASC (green), and merged channels (scale bar, 15 µm). Data are representative of at least three (a) or two (b) independent experiments.

**Supplementary Figure 7. Role of caspase-8 enzymatic activity in Pyrin-mediated cell death.** BMDMs were infected with *C. difficile* (MOI 10) in media containing propidium iodide (PI) for quantification of cell death kinetics. **(a)** Cell death monitoring in $Ripk3^{-/-}$ ($R3^{-/-}$) and $Ripk3^{-/-}Fadd^{-/-}$ ($R3^{-/-}Fadd^{-/-}$) BMDMs. **(b)** Cell death monitoring in WT BMDMs pre-treated with vehicle, VX-765, Z-IETD-fmk or VX-765 + Z-IETD-fmk for 30 minutes prior to infection. Each panel shows a representative picture including the brightfield and PI staining in red (scale bar 50 µm). Data are representative of at least three independent experiments. $****p<0.0001$ by 2way-ANOVA.
